# A non-metabolic role for the glucose transporter GLUT1 in N-Cadherin-dependent adhesion and fate in human radial glia

**DOI:** 10.64898/2026.12.03.770735

**Authors:** Njoud Al-Naama, Nicole Yatskar, Chengbing Wang, Catherine E Dyevich, Isabella Fogelman, Berk Mankaliye, Shawn Singh, Annette Izumi, Carlo Alberto Quaranta, Rose Graf, Arnold Kriegstein, Madeline G. Andrews, M. Elizabeth Ross, Caroline Alayne Pearson

## Abstract

Glucose transporter 1 (GLUT1) is best known for its role in cellular metabolism, yet whether it contributes to cell-fate decisions through non-metabolic mechanisms is unexamined. We found that GLUT1, a canonical glucose transporter, localizes to adherens junctions in apical radial glia (aRG) in the human fetal cortex and cerebral organoids. GLUT1 co-precipitates with N-Cadherin, stabilizing junctional complexes and restricting premature differentiation. Genetic disruption of GLUT1 reduced apical N-Cadherin levels, impaired junction integrity, altered aRG polarity, and disrupted neurogenesis, effects rescued by restoring N-Cadherin. These defects were equivalent in heterozygous and homozygous organoids, whereas overt metabolic disruption occurred only upon complete loss of GLUT1. A patient variant in the GLUT1 C-terminus disrupted the N-Cadherin interaction, reduced apical N-Cadherin, and randomized aRG division polarity in patient-derived organoids. We reveal a non-canonical role for GLUT1 as a structural regulator of progenitor behavior and suggest that progenitor adhesion contributes early to GLUT1 Deficiency Syndrome.

## Introduction

Cerebral cortex development requires precise coordination between metabolic programs and intrinsic and extrinsic cues that maintain neural progenitor cell (NPC) identity and regulate their transition into neurons (*1–6*). Apical radial glia (aRG), the progenitors of the cerebral cortex, must balance energy demands with adhesive interactions that preserve polarity and control delamination. Disruption of either process leads to profound defects in cortical architecture and neurodevelopmental disease (*7*, *8*).

Glucose transporter 1 (GLUT1) is the predominant mediator of glucose transport across the blood-brain barrier in the adult brain (*9*, *10*). Its critical role in metabolism is underscored by GLUT1 Deficiency Syndrome (GLUT1-DS), a developmental encephalopathy characterized by refractory early-onset epilepsy, developmental delay, variable intellectual disability, movement disorder, and acquired microcephaly (*9*, *11*). GLUT1 has therefore been studied almost exclusively in the context of nutrient transport and energy supply. However, biochemical evidence suggests that GLUT1 can bind to Cadherin proteins and play a role in protein localization (*12*). Adhesion molecules, such as N-Cadherin (*Cadherin 2*) and other adherens junction (AJ) components, are critical regulators of aRG organization and neurogenesis (*13–19*). Whether a canonical transporter such as GLUT1 could also contribute directly to cell adhesion has not been explored.

Here, we define a non-metabolic role for GLUT1 in early human cortical development. Using isogenic cerebral organoids (COs), we show that GLUT1 is localized to aRG adherens junctions and is required to maintain N-Cadherin (NCAD) expression. We show that loss of GLUT1 destabilizes junctions, randomizes division orientation, and drives premature neurogenesis. These phenotypes are equally severe in heterozygous and homozygous COs, whereas metabolomic and transcriptomic profiling shows that overt metabolic disruption occurs only upon complete loss. The interaction between GLUT1 and NCAD requires the GLUT1 C-terminal PDZ motif, and a GLUT1-DS pathogenic variant adjacent to this motif disrupts both the interaction with and expression of NCAD in patient-derived COs. Restoring NCAD in GLUT1-deficient aRG rescues the fate defect, indicating that GLUT1 shapes progenitor behavior through an adhesion-dependent mechanism separable from its canonical transport function.

## Results

### GLUT1 is localized to the adherens junctions of human apical radial glial cells

To characterize GLUT1 and NCAD localization in primary human developing cortical tissue, we performed immunohistochemical (IHC) analysis at gestational week (GW) 14. GLUT1 and NCAD expression accumulates at the apical surface of SOX2+ aRG (***Figure 1A-C***). The apical accumulation of GLUT1 and NCAD in SOX2+ aRG was recapitulated in day 35 cerebral organoids (COs) (***Figure 1D***). Endothelial GLUT1 expression appeared uniform across cells in the human developing cortex during the early neurogenic period (GW14) (***Supplemental Figure 1A***). RNAScope confirmed that *SLC2A1* is predominantly expressed in the ventricular zone (VZ) in day 35 COs (***Figure 1E***). In contrast, *SLC2A3,* which is associated with neurons (*20*), is sparsely expressed at the VZ edge (***Figure 1E***). A similar expression pattern was observed in the mouse embryonic cortex at E13.5 (***Supplemental Figure 1B-C***). Thus, human aRG express GLUT1, which accumulates at the apical surface (***Figure 1F***).

**Figure 1:**
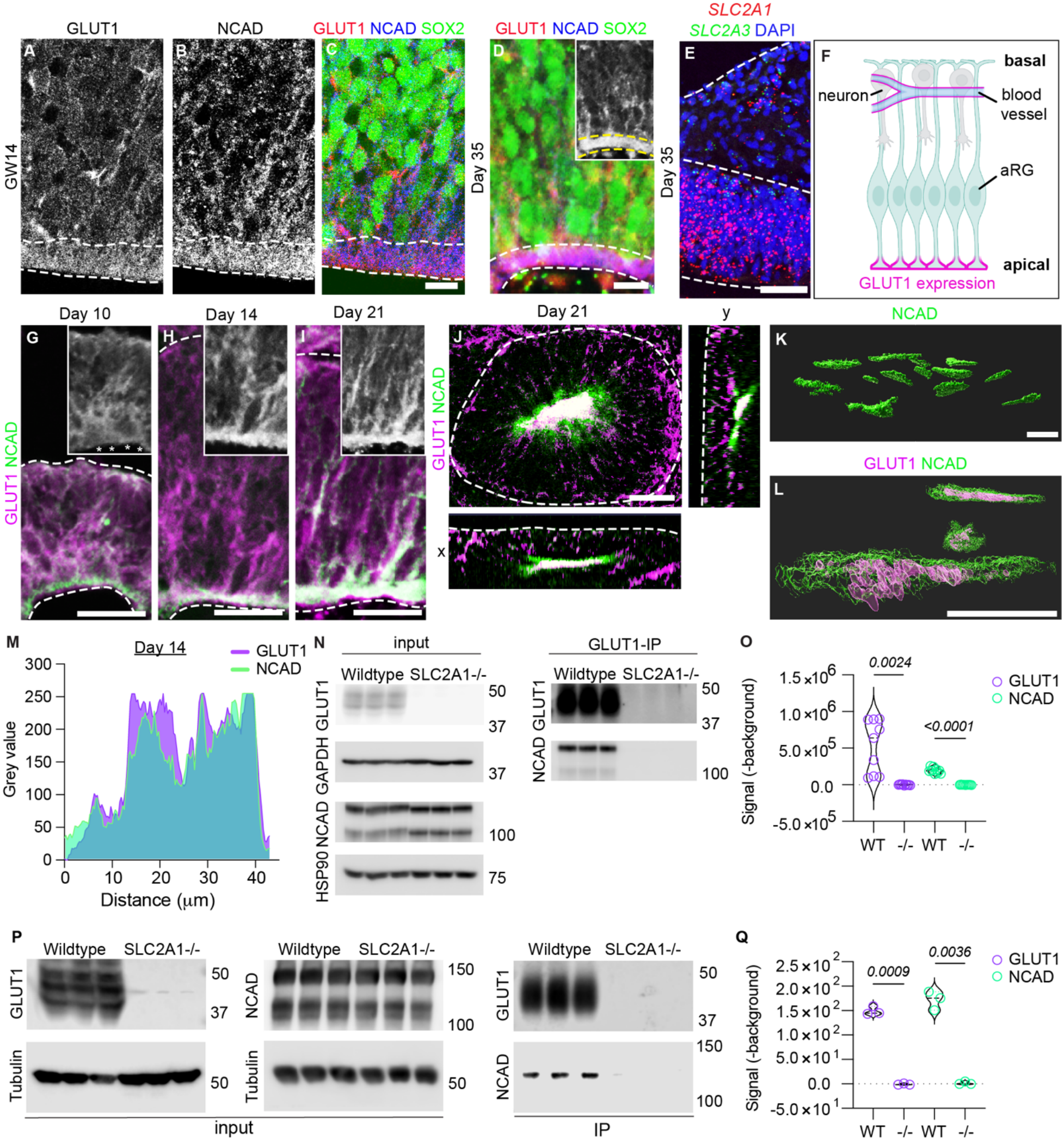
GLUT1 and N-Cadherin physically interact at the adherens junctions of human apical radial glia. (**A-C**) Expression of GLUT1 and NCAD in SOX2+ apical radial glia at gestational week (GW) 14. (**D**) GLUT1 and NCAD expression in SOX2+ apical radial glia in cerebral organoids (COs) at day 35. (**E**) RNAScope analysis of *SLC2A1* and *SLC2A3* expression in COs at day 35. (**F**) Schematic illustrating GLUT1 expression in aRG and endothelial cells in the early cortex. (**G-I**) Time course analysis of GLUT1 and NCAD expression at day 10, 14, and 21 in COs. Insets: single-channel image of GLUT1. (**J-L**) Whole-mount analysis of GLUT1 and NCAD within the apical domain of a neural rosette in a 21-day-old CO. 3D rendering of isolated lumens expressing NCAD at adherens junctions, with GLUT1 showing close colocalization. (**M**) Representative line colocalization analysis of GLUT1 and NCAD at the apical surface of aRG in day 14 COs. (**N**) Western blot analysis following GLUT1 immunoprecipitation (IP) with NCAD and GLUT1 in input and IP samples in wildtype and *SLC2A1-/-* HEK293 cells. (**O**) The graph shows the background-subtracted signal for NCAD protein in wildtype and SLC2A1-/- HEK293 cells. (**P**) Western blot following GLUT1 IP and immunoblotting with NCAD and GLUT1 in wildtype and SLC2A1-/- neural progenitor cells. (**Q**) Quantification of NCAD binding in neural progenitor cells. *O and Q: Welch’s t-test, n=3 batch differentiations. Scale bars: A-D 10μm, E 25μm, G-I 20μm, J 50μm, K-L 100μm. Black dashed line in violin plots represents the mean ±SEM*.

GLUT1 is broadly expressed at low levels at day 10, when NCAD is expressed at the apical surface (***Figure 1G***). By day 14, GLUT1 expression becomes more restricted to the apical surface and overlaps with NCAD expression (***Figure 1H***). GLUT1 localization at the apical surface is also observed at day 21 (***Figure 1I***). RT-PCR analysis of *SLC2A1* and *CDH2* in COs confirmed increased expression of both genes between days 7 and 14 (***Supplemental Figure 1D***). The increase in *CDH2* expression between days 7 and 14 coincides with the loss of *CDH1* (***Supplemental Figure 1D***), consistent with previously published reports (*21*, *22*). This suggested that the increase in *SLC2A1* and accumulation at the apical surface coincided with the transition from neuroepithelial cell to aRG. Analysis of sparsely labeled Sendai-GFP COs at days 10 and 14 determined that cells within the neuroepithelial buds had transitioned from neuroepithelial cell to aRG morphology (***Supplemental Figure 1E-F***). Between days 14 and 21, aRG transitioned from symmetric divisions to asymmetric divisions, as evidenced by the generation of TBR2+ intermediate progenitors (IPs) and NGN2+ neurogenic aRG (***Supplemental Figure 1G-I***). Thus, GLUT1 localization is polarized in aRG before the transition to asymmetric, neurogenic divisions.

### GLUT1 colocalizes with adherens junction protein N-Cadherin in apical radial glia

To further define the relationship between GLUT1 and NCAD, we performed whole-mount analyses of COs at day 21. Using 3D-rendering software, we visualized and isolated apical NCAD expression and demonstrated strong overlap with GLUT1 (***Figure 1J-L***). Quantitative colocalization analysis (Pearson’s *R*) indicated that GLUT1 is preferentially associated with AJ components NCAD and β-catenin, showing markedly weaker overlap with Occludin (OCLN) and Tight Junction Protein 1 (TJP1) (***Supplemental Figure 1J-M***). Additionally, line colocalization plots of GLUT1 and NCAD in AJs at day 14 demonstrate marked overlap of expression (***Figure 1M***).

### GLUT1 physically interacts with N-Cadherin

To test whether GLUT1 and NCAD physically interact, we performed immunoprecipitation (IP) followed by Western blot in wild-type and SLC2A1-/- HEK293 cells (***Figure 1N***). This assay confirmed that GLUT1 interacts with NCAD and that the interaction is GLUT1-dependent. GLUT1 and NCAD IP signals were robustly detected in wildtype samples but were absent in SLC2A1−/− cells (***Figure 1N***). As we detected no specific GLUT1 or NCAD signal in negative-control IPs, we did not calculate interaction ratios for these samples and plotted them as zero (***Figure 1O***). To confirm that this binding occurs in human NPCs, we performed IP with a GLUT1 antibody in wildtype and SLC2A1-/- NPCs generated *in vitro*. This confirmed a physical interaction between GLUT1 and NCAD in human NPCs (***Figure 1P-Q***).

### GLUT1 loss reduces N-Cadherin expression and destabilizes junctions

We next asked how loss of SLC2A1 impacts AJ and TJ protein expression in COs generated from control and *SLC2A1*-deficient human embryonic stem cells using an unguided protocol to avoid glycolysis-biased metabolic programming and increase morphological complexity (*23*) (see Materials and Methods; ***Supplemental Figure 1N-U***). To control for genetic background, all CO lines were isogenic and derived from a single CRISPR editing event, yielding two control clones, one heterozygous clone, and two independent homozygous clones. Western blot analyses demonstrated that GLUT1 was significantly reduced/absent at days 14 and 21 in SLC2A1+/- and SLC2A1-/- COs (***Supplemental Figure 1V-W, Supplemental Figure 2-H-K***). GLUT3 expression levels do not change in the absence of GLUT1, suggesting GLUT3 does not compensate for GLUT1 loss in SLC2A1+/- or SLC2A1-/- COs (***Supplemental Figure 1X***).

Alongside GLUT1 loss, we detected a significant decrease in NCAD expression at the apical surface of SLC2A1+/- and SLC2A1-/- aRG at day 14 and day 21 (***Figure 2A-G, Supplemental Figure 2A-G***). Western blot analysis confirmed reduced GLUT1 and NCAD abundance in SLC2A1+/- and SLC2A1-/- COs, while GLUT3 abundance remained unchanged (***Supplemental Figure 2H-K***). NCAD glycosylation was not overtly affected by SLC2A1 deficiency, suggesting that the observed apical NCAD reduction is not driven by reduced UDP-GlcNAc availability and does not support a glycosylation-dependent maturation defect as the basis for reduced NCAD (***Supplemental Figure 2L-N***). Other junctional proteins, TJP1 and OCLN, are also reduced in SLC2A1+/- and SLC2A1-/- COs, whereas β-catenin levels appear unaffected (***Supplemental Figure 3A-K***). To determine whether GLUT1 loss disrupts junction morphology, we visualized control, SLC2A1+/- and SLC2A1-/- aRG at day 21 using transmission electron microscopy. To assess junctions, we measured the intercellular distance between neighboring aRG and found significantly increased spaces between SLC2A1-/- aRG (***Figure 2H-M***). Together, these data demonstrate reduced apical NCAD expression and decreased junctional stability, supporting a general disruption of adhesion-associated networks.

**Figure 2:**
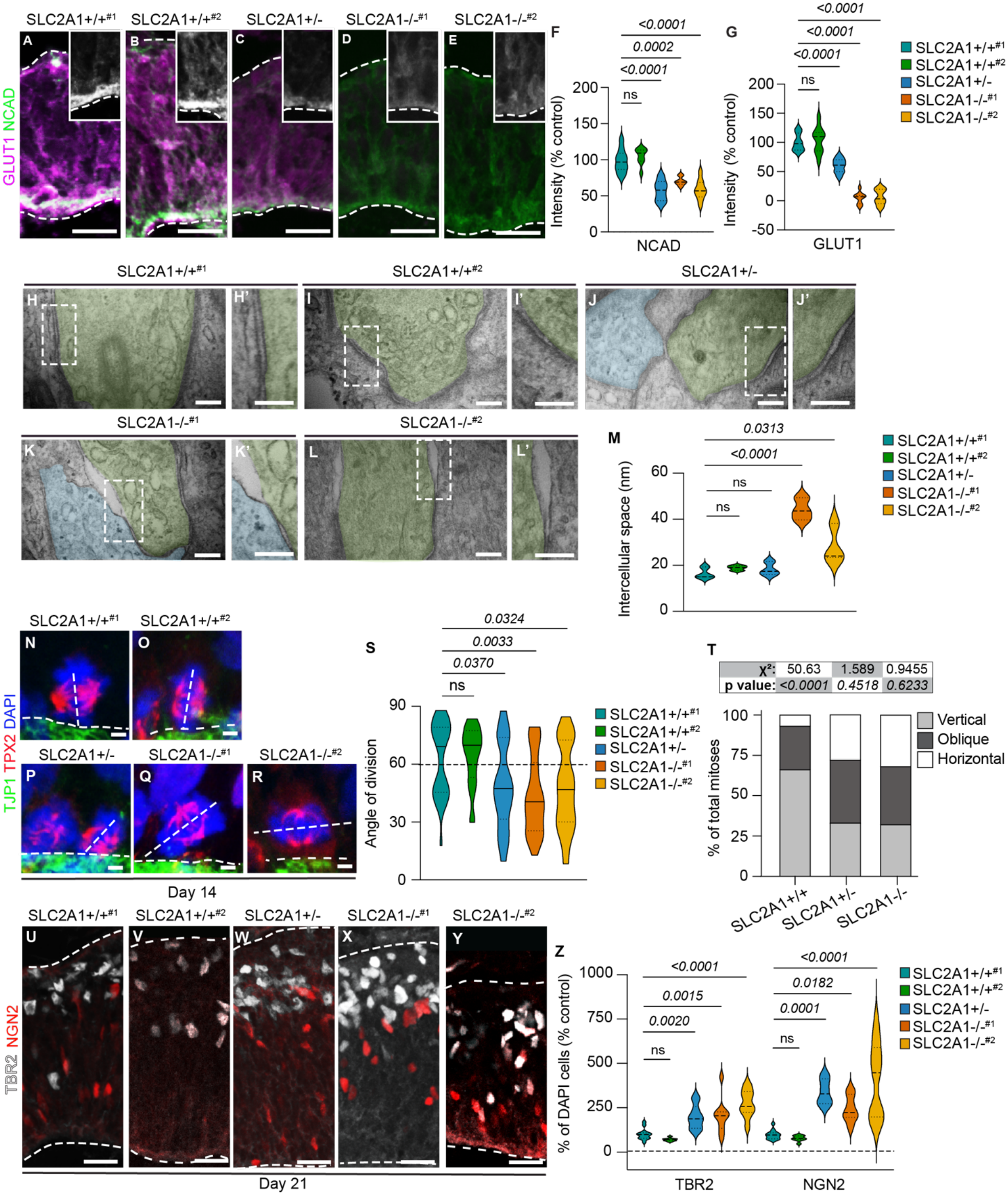
Loss of GLUT1 reduces N-Cadherin expression at apical radial glial adherens junctions and increases asymmetric neurogenic divisions. (**A-E**) Immunohistochemical analysis of GLUT1 and NCAD expression in control, SLC2A1+/- and SLC2A1-/- COs at day 14. Insets: single-channel image of NCAD. (**F-G**) Quantification of apical NCAD and GLUT1 intensity in control, SLC2A1+/- and SLC2A1-/- COs at day 14. (**H-L**) TEM micrographs of aRG in control, SLC2A1+/- and SLC2A1-/- COs at day 21. aRG are pseudocolored to highlight the interface. White dashed boxes demarcate insets. (**M**) Quantification of distance between aRG in control, SLC2A1+/- and SLC2A1-/- COs at day 21. (**N-R**) Analysis of TPX2+ aRG division relative to TJP1+ luminal surface in control, SLC2A1+/- and SLC2A1-/- cerebral organoids at day 14. (**S**) Quantification of the angle of division of aRG in control, SLC2A1+/-, and SLC2A1-/- COs at day 14. (**T**) Proportion of aRG dividing vertically (60-90), obliquely (30-60), and horizontally (0-30) and Chi-squared test results in control, SLC2A1+/-, and SLC2A1-/- COs at day 14. (**U-Y**) Analysis of TBR2+ intermediate progenitors and NGN2+ neurogenic progenitors at day 21 in control, SLC2A1+/-, and SLC2A1-/- COs. (**Z**) Quantification of the percentage of DAPI+ cells expressing TBR2+, and NGN2+ in control, SLC2A1+/-, and SLC2A1-/- COs at day 21. *F, G, M, S, Z: One-way ANOVA, n=3 batch differentiations. T: Chi-squared test of observed vs. expected. n=3 batch differentiations. Scale bars: A-E 20μm, H-L 200nm, N-R 1μm, U-Y 10μm. Black dashed lines in violin plots and solid black lines in S represent the mean ±SEM*.

### Loss of GLUT1 leads to randomly oriented aRG divisions and premature differentiation

Junction stability and loss of NCAD are associated with misoriented mitoses and premature differentiation (*15–19*, *24*). To determine whether GLUT1 loss affects aRG angle of division, aRG spindles were labeled with TPX2 (*25*), and division orientation was measured relative to the TJP1+ luminal surface (***Figure 2N-R***). Control aRG divided predominantly vertically, with mean angles >60° (62.39° and 64.36°) (***Figure 2S***). In contrast, SLC2A1+/- and SLC2A1-/- aRG showed randomized orientations, with reduced mean angles (48.63°, 44.13°, and 48.13° across genotypes), indicating a shift toward oblique/horizontal divisions (***Figure 2S***). To assess this further, we binned division angles into vertical (60-90°), oblique (30-60°), or horizontal (0-30°) categories and compared them to a uniform distribution using chi-squared tests (***Figure 2T***). Control aRG significantly deviated from uniformity, reflecting a strong bias toward vertical divisions (***Figure 2T***; χ^2^ 50.63, p=<0.0001). In contrast, both SLC2A1+/- and SLC2A1-/- aRG did not differ from a uniform distribution, consistent with randomized spindle orientation (***Figure 2T***; χ^2^ 1.589 het, 0.9455 hom, p=0.4518 het, 0.6233 hom). Together, these data indicate that GLUT1 loss randomizes aRG division angles and shifts divisions, consistent with disrupted polarity and junctional stability.

We next confirmed that randomized divisions shifted aRG towards neurogenic divisions by quantifying the proportion of TBR2+ IPs and NGN2+ neurogenic aRG in SLC2A1+/- and SLC2A1-/- COs relative to controls at day 21. These findings showed increased generation of TBR2+ IPs and neurogenic NGN2+ aRG in both SLC2A1+/- and SLC2A1-/- COs, indicating a premature transition to asymmetric divisions upon loss of GLUT1 in aRG (***Figure 2U-Z***). Subsequently, at day 35, we observed increased CTIP2+ and FOXP1+ neurons in SLC2A1+/- and SLC2A1-/- COs compared with controls (***Figure 3A-F***).

**Figure 3:**
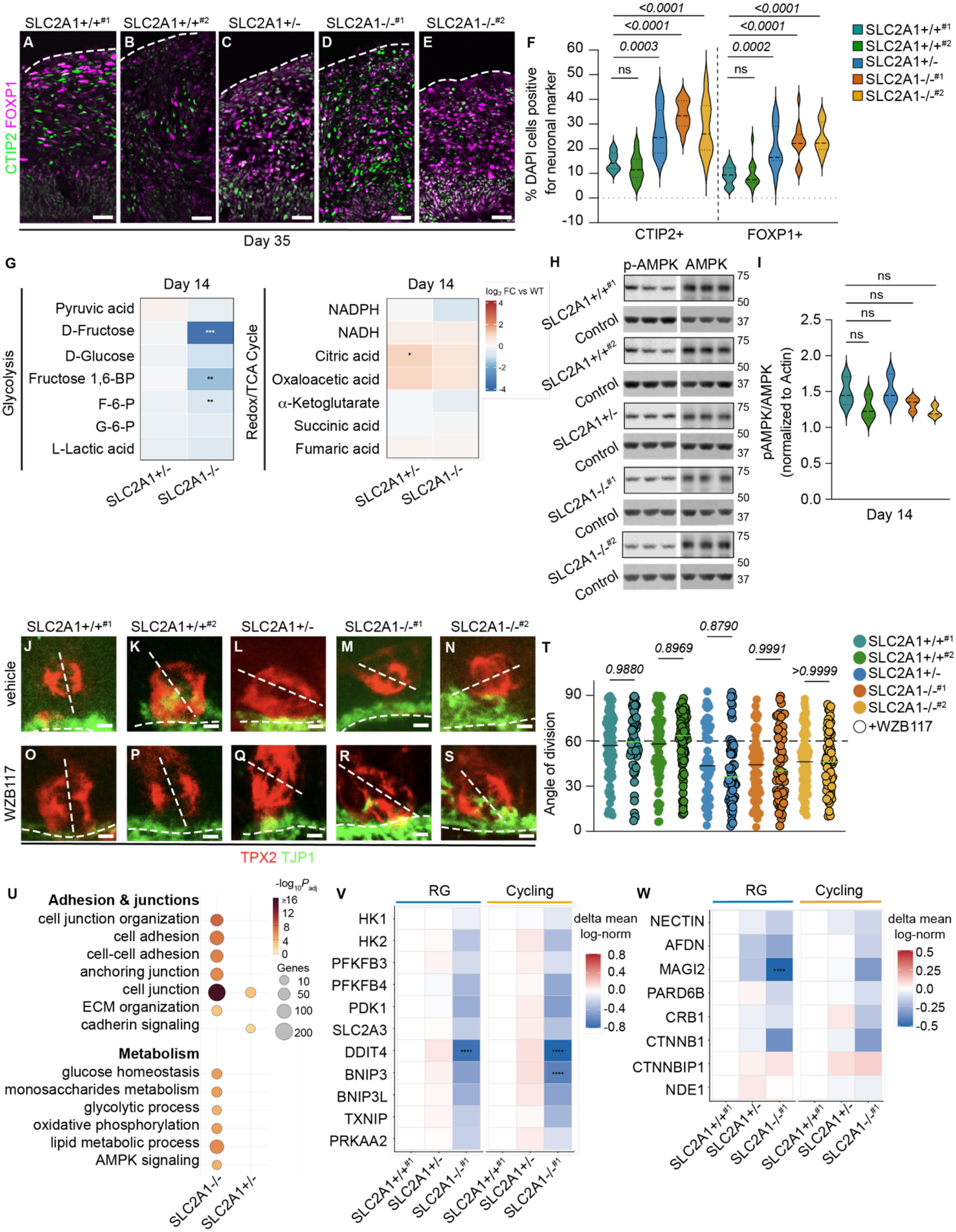
Metabolic defects are separable from cell fate and adhesion phenotypes observed in SLC2A1-deficient apical radial glia. (**A-E**) Analysis of CTIP2+ and FOXP1+ neurons in control, SLC2A1+/- and SLC2A1-/- COs at day 35. **(F**) Quantification of the proportion of DAPI+ cells that are CTIP2+ or FOXP1+ in control, SLC2A1+/-, and SLC2A1-/- COs at day 35. (**G**) Mass Spectrometry analysis comparing log2fold relative to control of glycolytic and TCA cycle intermediates in SLC2A1+/- and SLC2A1-/- COs at day 14. (**H**) Western blot analysis of phosphorylated AMPK (pAMPK) and AMPK levels in control, SLC2A1+/- and SLC2A1-/- COs at day 14. (**I**) Quantification of the pAMPK/AMPK ratio in control, SLC2A1+/- and SLC2A1-/- COs at day 14. (**J-S**) Angle of TPX2+ aRG divisions relative to TJP1+ luminal surface in control, SLC2A1+/- and SLC2A1-/- day 14 COs treated with vehicle and WZB117 for 24 hours. (**T**) Quantification of division angle in control, SLC2A1+/- and SLC2A1-/- aRG treated with vehicle or WZB117. (**U**) Dot plot analysis of GO terms related to metabolism and cell adhesion/junctions misregulated in SLC2A1+/- and SLC2A1-/- RG on day 21. (**V-W**) Heatmaps of delta mean log-norm of significantly misregulated differentially expressed genes related to metabolism/stress and cell adhesion/junctions in control, SLC2A1+/- and SLC2A1-/- RG and cycling cells at day 21. *F: One-way ANOVA, n=3 independent batch differentiations. G: One-way ANOVA with Tukey’s post hoc test versus control (ANOVA p-values adjusted across metabolites and time points, Benjamini-Hochberg; *p<0.05, **<0.01, ***<0.001), n=5 independent batch differentiations per clone, batch-corrected with ComBat. I, T: Two-way ANOVA, n=3 independent batch differentiations. Scale bars: A-E 25 μm, J- S 2 μm. Black dashed line in violin plots and solid black lines in T represent the mean ±SEM*.

Loss of GLUT1 did not increase apoptosis at day 21, as measured by cleaved caspase-3 (***Supplemental Figure 3L-Q***), indicating that the alterations in progenitor populations are not due to cell death. Additionally, at day 14, SLC2A1-/- COs exhibited no overt changes in proliferation (***Supplemental Figure 3R-X***). At the same stage, SLC2A1+/- COs exhibited a subtle yet significant decrease in EdU+ cells, while the proportion of cells expressing the mitotic marker phospho-histone H3 (PH3) was unaffected (***Supplemental Figure 3W-X***). Thus, loss of SLC2A1 in aRG shifts divisions toward asymmetric divisions that generate IPs and neurogenic RG, without affecting aRG survival.

### Overt metabolic stress was only observed in GLUT1-homozygous cerebral organoids

The adhesion and fate phenotypes observed were comparable in both SLC2A1+/- and SLC2A1-/- COs, therefore we asked whether they coincided with similar metabolic perturbations. We performed liquid chromatography-mass spectrometry (LC-MS) at days 14 and 21, and targeted metabolic profiling revealed stage-dependent alterations following GLUT1 loss (***Figure 3G, Supplemental Figure 4A***). At day 14, SLC2A1-/- COs exhibited reductions in glycolytic intermediates, including fructose-6-phosphate and fructose-1,6-bisphosphate, while pyruvate and lactate levels were largely unchanged (***Figure 3G***). By day 21, SLC2A1-/- COs showed more extensive alterations in glycolytic and redox metabolites, including reduced glucose, fructose, NADH, and NADPH, with additional changes in TCA-cycle intermediates (***Supplemental Figure 4A***). Notably, the metabolic consequences of GLUT1 loss differed between SLC2A1+/- and SLC2A1-/- COs. At day 14, no significant differences in glycolytic intermediates between control and SLC2A1+/- COs were observed (***Figure 3G***). Citric acid and oxaloacetic acid were significantly increased in SLC2A1+/- COs at day 14 and 21, suggesting a potential compensatory mechanism fueling the TCA cycle is active upon haploinsufficiency (***Figure 3G, Supplemental Figure 4A***). Regardless, these changes did not consistently correlate with the aRG adhesion, polarity, and cell-fate phenotypes observed across both genotypes.

Metabolic stress-sensing can be detected by an increase in pAMPK relative to AMPK. This ratio is unaffected at day 14 in control, SLC2A1+/- and SLC2A1-/- COs (***Figure 3H-I***), suggesting the AMPK pathway has not been activated. By day 21, a significant increase in the pAMPK/AMPK ratio is detected in SLC2A1-/- COs, while in SLC2A1+/- this ratio is unaffected compared to control (***Supplemental Figure 4B-C***). Together, these data indicate that the adhesion phenotypes associated with both SLC2A1+/- and SLC2A1-/- COs identified at day 14 are separable from overt metabolic defects.

### Acute GLUT1 function inhibition does not disrupt apical radial glial adhesion or division orientation

To determine whether inhibiting GLUT1 function can recapitulate the cell-fate phenotype associated with loss of GLUT1, we pharmacologically blocked GLUT using WZB117. WZB117 acutely abolishes glucose uptake, and prolonged treatment would induce energetic failure and cell death. Therefore, a 24-hour treatment between day 13 and 14 was used to induce glycolytic and cellular stress transcriptional responses in control COs, as evidenced by increased expression of *HK2* and *DDIT4* (***Supplemental Figure 4D***). These changes were not observed in *SLC2A1*-deficient COs, consistent with GLUT1-dependent inhibition of glucose utilization (***Supplemental Figure 4D***). Despite the metabolic transcriptional responses, WZB117 did not alter aRG division angle (***Figure 3J-T***) or NCAD and GLUT1 expression (***Supplemental Figure 4E-P***) in control COs or SLC2A1-deficient COs. Thus, acute blockade of GLUT1 function is not sufficient to recapitulate the NCAD expression and aRG division orientation phenotypes observed in SLC2A1-deficient COs.

Conversely, we supplemented cultures with methyl pyruvate to bypass GLUT1 function and supply a downstream carbon source. Methyl pyruvate treatment between days 10 and 14, coinciding with the interval over which GLUT1 and NCAD become apically localized, significantly reduced *HK2* and decreased *DDIT4* expression in control and *SLC2A1-/-* COs, whereas these transcripts were not significantly altered in heterozygous COs (***Supplemental Figure 5A***). Methyl pyruvate did not restore aRG division angle in SLC2A1-deficient COs (***Supplemental Figure 5B-L***). Similarly, NCAD or GLUT1 levels at the apical surface of SLC2A1-deficient aRG were not impacted (***Supplemental Figure 5M-X***). Thus, neither inhibiting GLUT1 function nor supplying a downstream carbon source altered apical NCAD expression or division orientation, suggesting the interaction with NCAD is required to mediate GLUT1’s role in aRG polarity.

### Metabolism-related terms are only misregulated in SLC2A1-/- radial glia

To investigate the transcriptional changes associated with GLUT1-deficiency in early aRG, we performed single-cell RNA Sequencing (scRNA-seq) with control^#1^, SLC2A1+/-, and SLC2A1-/- ^#1^ COs on days 21 and 35. Quality control removed 9,995 cells (9.0%), and we grouped an average of 16,900 cells per genotype/timepoint into cell types through unsupervised clustering. UMAPs demonstrated that the expected cell clusters were present in each genotype, with RG clusters (characterized by expression of *PAX6, SOX2, HES1, VIM, NES, SLC1A3*) being the predominant cell type at day 21, and excitatory neurons (expressing *SLC17A6, SYT1, SNAP25*) comprising the largest clusters at day 35 (***Supplemental Figure 6A-B***). We also confirmed the predominance of *SLC2A1* expression in RG clusters, and the reduction of *SLC2A1* in SLC2A1+/- and SLC2A1-/- COs (***Supplemental Figure 6C-F***).

At day 21, while several Gene Ontology (GO) terms related to metabolism were enriched in SLC2A1-/- RG, including downregulation of glycolytic and glucose-homeostasis programs alongside enrichment of oxidative phosphorylation, metabolism terms were not enriched in SLC2A1+/- RG (***Figure 3U***). Analysis of glycolysis and stress-related DEGs highlighted an interesting divergence between the day 21 SLC2A1+/- and SLC2A1-/- RG- and cycling cell-associated datasets. Several key glycolysis genes, including *HK1, and PDK1*, were markedly downregulated in SLC2A1-/- RG at day 21, while SLC2A1+/- cells showed no overt reductions (***Figure 3V***). Reduced glycolysis gene expression correlated with decreased expression of stress-response genes, including *DDIT4* and *PRKAA2,* in SLC2A1-/- RG and cycling cells (***Figure 3V***). In SLC2A1+/- RG and cycling cells, these genes appear slightly elevated or similar to control, revealing a divergent metabolic gene expression profile in SLC2A1+/- and SLC2A1-/- progenitors (***Figure 3V***). Together, these data support our metabolomic analyses that indicate that the adhesion phenotypes associated with both SLC2A1+/- and SLC2A1-/- COs identified at day 14 are the primary defect and separable from metabolic defects.

### Adhesion/junction-related genes are misregulated in SLC2A1-deficient progenitor populations

GO analysis demonstrated that adhesion and junctional terms are misregulated in both SLC2A1+/- and SLC2A1-/- RG at day 21. Adhesion/polarity genes were misregulated in both SLC2A1+/- and SLC2A1-/- RG, including *CRUMBS1 (CRB1) and Beta-Catenin* (*CTNNB1*) (***Figure 3W***). The inhibitor of CTNNB1, *CTNNBIP1*, is upregulated in both SLC2A1+/- and SLC2A1-/- RG (***Figure 3W***). The coordinated downregulation of these genes underscores GLUT1’s role in maintaining the structural integrity of RG junctions. The upregulation of *PARD6B* and *NDE1* in SLC2A1+/- suggests a compensatory, albeit insufficient, response to adherens junction destabilization (***Figure 3W***).

### Single-Cell transcriptomics support a shift towards neurogenesis in GLUT1-deficient cerebral organoids

Analysis of cell-type proportions across genotypes and time points confirmed increased neuronal populations at the expense of RG in SLC2A1+/- and SLC2A1-/- COs at day 35. Cycling cells were also markedly reduced in SLC2A1-/- COs at day 35 (***Supplemental Figure 6G***). These differences are reflected by changes in genes related to cell cycle and division, progenitor identity, and neurogenesis, in both RG and cycling cell clusters (***Supplemental Figure 6H-J; Supplemental Tables 1-4***). We found reduced expression of progenitor genes including *PAX6, SOX9,* and *HES5* in SLC2A1-/- RG and in cycling cells of both genotypes, with more modest changes in SLC2A1+/- RG (cycling cells characterized by expression of *MKI67, TOP2A, PCNA*) (***Supplemental Figure 6I***). A panel of neuronal genes was significantly upregulated in cycling cells of both genotypes, most prominently in SLC2A1-/- RG, including *DCX* and *STMN2* (***Supplemental Figure 6J***). Decreased progenitor marker expression together with elevated neuronal markers suggests enhanced progression through transient neurogenic progenitor states in both SLC2A1+/- and SLC2A1-/- cycling cells. Together, our transcriptional analyses support a role for GLUT1 in aRG adhesion and polarity that is separable from its role in glucose metabolism.

### N-Cadherin misexpression rescues cell fate defects in GLUT1-deficient aRG

Therefore, we asked whether NCAD overexpression was sufficient to rescue SLC2A1-deficiency-related phenotypes. We modified an Adenovirus type 5-GFP virus (Ad-GFP) that preferentially targets aRG to overexpress human NCAD, and infected COs at day 18 with unmodified Ad-GFP and Ad-GFP-hNCAD (*32*) (***Figure 4***). NCAD levels were increased 3.8-fold on average in NCAD-GFP-expressing aRG compared to control GFP-expressing aRG (***Supplemental Figure 7A-C***).

**Figure 4:**
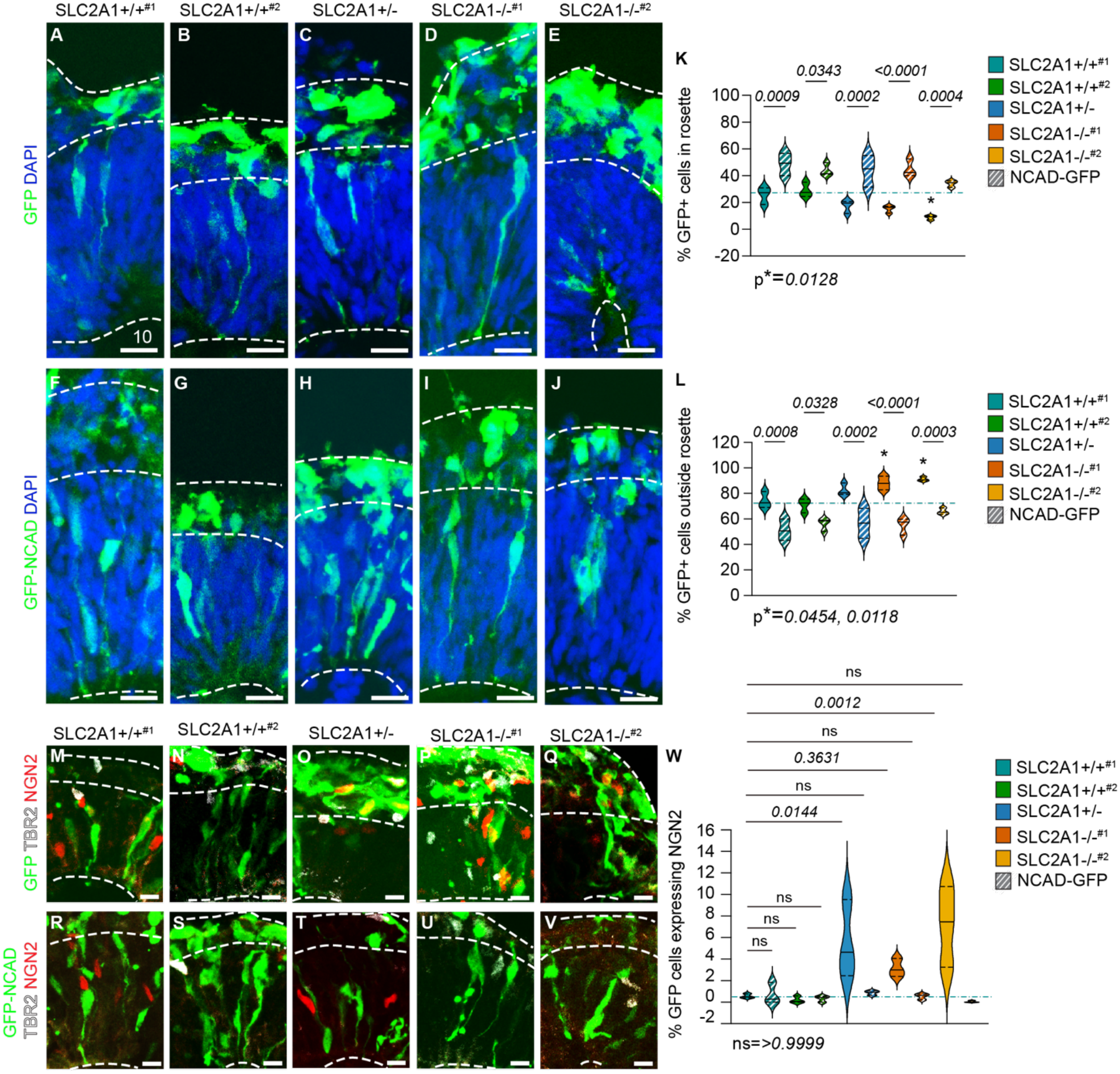
N-Cadherin overexpression restores cell fate in SLC2A1-deficient apical radial glia. (**A-E**) Immunohistochemical analysis of GFP and DAPI in control, SLC2A1+/- and SLC2A1-/- COs at day 21. COs were infected with Ad-GFP on day 18. (**F-J**) Immunohistochemical analysis of GFP and DAPI in control, SLC2A1+/- and SLC2A1-/- COs at day 21. COs were infected with Ad-hNCadherin-GFP on day 18. (**K-L**) Quantification of the percentage of GFP+ cells inside and outside neural rosettes in control, SLC2A1+/- and SLC2A1-/- COs infected with Ad-GFP or Ad-hNCadherin-GFP. (**M-Q**) Immunohistochemical analysis of GFP, TBR2 and NGN2 in control, SLC2A1+/- and SLC2A1-/- COs at day 21. COs were infected with Ad-GFP on day 18. (**R-V**) Immunohistochemical analysis of GFP, TBR2 and NGN2 in control, SLC2A1+/- and SLC2A1-/- COs at day 21. COs were infected with Ad-hN-Cadherin-GFP on day 18. (**W**) Quantification of the percentage of GFP+ cells expressing NGN2 in control, SLC2A1+/- and SLC2A1-/- COs infected with Ad-GFP or Ad-hN-Cadherin-GFP. *K, L, W: Two-way ANOVA, n=3 independent batch differentiations*. *Scale bars: 10 μm. Black solid lines in violin plots represent the mean ±SEM. Dashed teal line in K, L, and W represents the mean of SLC2A1+/+^#1^ -Ad-GFP. P value in K represents the statistical difference between SLC2A1+/+#1 +Ad-GFP and SLC2A1-/-#2 +Ad-GFP. P value in L represents the statistical difference between SLC2A1+/+#1 +Ad-GFP and SLC2A1-/-#1+Ad-GFP and SLC2A1-/-#2 +Ad-GFP, respectively. ns in W p= >0.9999*.

Analysis at day 21 showed that the proportion of GFP+ cells within rosettes was higher in control COs than in SLC2A1-deficient COs (***Figure 4A-E, K***). However, misexpression of NCAD in aRG significantly increased the proportion of GFP+ cells within rosettes in all genotypes (***Figure 4F-K***). Similarly, the percentage of GFP+ cells outside the rosette decreased in all COs with NCAD misexpression, consistent with NCAD’s role in cell-cell adhesion (***Figure 4L***).

Next, we assessed the fate of GFP+ cells. Consistent with the premature differentiation phenotype described in SLC2A1-deficient COs, the proportion of GFP+NGN2+ cells was elevated in SLC2A1+/− and SLC2A1−/−#2 COs expressing Ad-GFP compared with control COs (***Figure 4M–Q, W***). NCAD overexpression reduced the proportion of GFP+NGN2+ cells to control levels in GLUT1-deficient COs. However, this population was not significantly altered in control aRG overexpressing NCAD (***Figure 4R–W***). The proportion of GFP+TBR2+ cells showed a similar, albeit nonsignificant, trend (***Supplemental Figure 7D***). Thus, N-CAD overexpression in SLC2A1-deficient COs was sufficient to reverse the increase in NGN2+ neurogenic aRG, supporting a role for NCAD in regulating aRG fate downstream of GLUT1.

### The C-terminal PDZ motif of GLUT1 mediates its interaction with N-Cadherin

Our data suggest that SLC2A1 deficiency decreases NCAD protein and destabilizes AJs. *CDH2* transcript levels are not affected in SLC2A1-deficient progenitors at day 21 (***Supplemental Figure 7E***), and NCAD is appropriately glycosylated in SLC2A1+/- and SLC2A1-/- COs (***Supplemental Figure 2L-N***). The last 4 amino acids of GLUT1 (D489-V492) encode a PDZ motif known to interact with intracellular trafficking and scaffold proteins (*28*). We therefore asked whether this motif mediates the GLUT1-NCAD interaction. We performed IP assays using HEK293 cells expressing wildtype GLUT1 or GLUT1 lacking DSQV (GLUT1Δ). Normalized to input GLUT1, NCAD recovery was reduced by approximately 67% in GLUT1Δ relative to wildtype (***Figure 5A-B***), indicating that loss of the PDZ motif disrupts the GLUT1-NCAD interaction. GLUT1 is therefore part of a complex that includes NCAD and a PDZ-domain protein (***Figure 5C***).

**Figure 5:**
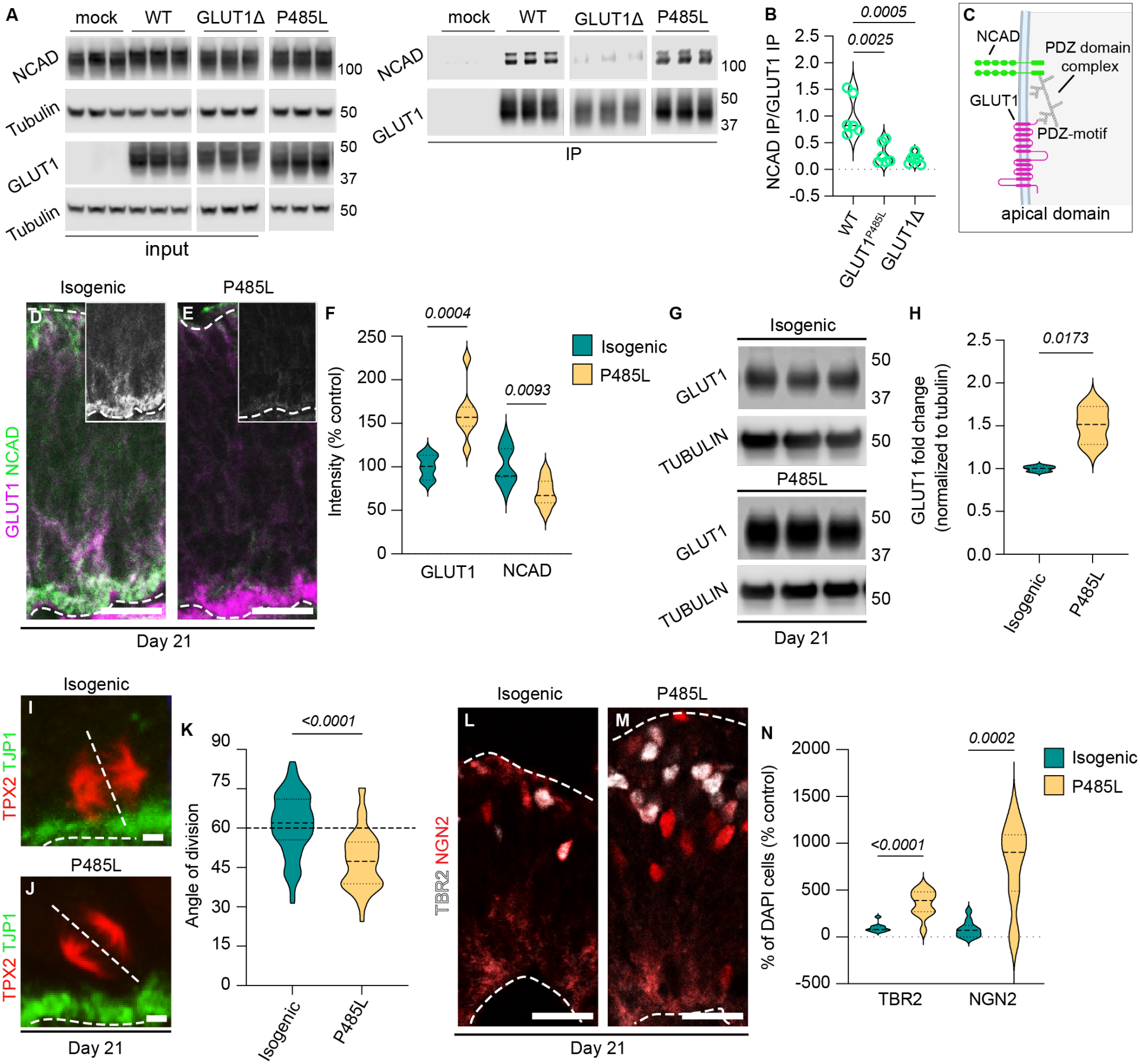
Disruption of GLUT1 C-terminal PDZ motif – N-Cadherin binding leads to reduced surface localization, decreased N-Cadherin expression, and loss of apical radial glial division polarity. (A) Western blot analysis of input lysates before GLUT1 immunoprecipitation (IP) and IP’d lysates. **(B)** Quantification of NCAD IP with wildtype GLUT1, GLUT1Δ, and GLUT1^P485L^. **(C)** Schematic depicting the proposed interaction between GLUT1 and NCAD at the apical surface of aRG. **(D-E)** IHC analysis of GLUT1 and NCAD in isogenic control and GLUT1^P485L^ COs on day 21. Insets: single-channel images of NCAD. **(F)** Quantification of immunofluorescence intensity in isogenic control and GLUT1^P485L^ COs on day 21. (**G**) Western blot analysis of GLUT1 protein in day 21 isogenic control and P485L COs. **(H)** Quantification of GLUT1 abundance relative to tubulin in day 21 isogenic control and P485L COs. **(I-J)** Immunohistochemical analysis of TPX2 and TJP1 in day 21 isogenic control and P485L aRG. **(K)** Quantification of aRG division angle relative to TJP1+ apical surface. (**L-M**) Immunohistochemical analysis of TBR2 and NGN2 in day 21 isogenic control and P485L aRG. (**N**) Quantification of the proportion of DAPI+ cells expressing TBR2 or NGN2 in isogenic control and P485L COs at day 21. *B, K, N: n=3 technical replicates, Welch’s t-test. F, H: n=3 batch differentiations, Student’s t-test. Scale bars: D, E, L, M 20 μm; I, J 2 μm. The black dashed lines in the violin plots represent the mean ±SEM*.

### The pathogenic GLUT1 variant P485L reduces the interaction with N-Cadherin

The pathogenic GLUT1-DS variant P485L lies in the C-terminal cytoplasmic tail of GLUT1, four amino acids upstream from the PDZ motif, and has been reported to disrupt cadherin interactions in patient-derived fibroblasts by destabilizing C-terminal binding (*12*). P485L lies outside of the PDZ motif, but modeling with DynaMut on the AlphaFold structure of GLUT1 predicted increased backbone flexibility at residue 485 extending into residues 489-491, with no change in predicted folding stability (***Supplemental Figure 7F***). Expression of wildtype GLUT1 or GLUT1 harboring the P485L variant in HEK293T cells, followed by IP, demonstrated a reduced interaction between NCAD and GLUT1^P485L^ (***Figure 5A-B***). GLUT1^P485L^ and GLUT1Δ also reduced cell-surface localization, as shown by biotinylation assays in HeLa cells (***Supplemental Figure 7G***). Surface GLUT1 was expressed as a fraction of input GLUT1, reflecting impaired surface delivery rather than a difference in GLUT1 expression.

We then analyzed NCAD and GLUT1 expression in COs generated from patient-derived iPSCs harboring the P485L variant and isogenic corrected control iPSCs. IHC and Western blot showed increased GLUT1 expression in GLUT1^P485L^ COs, and RT-PCR also showed this increase in GLUT1^P485L^ iPSCs compared with isogenic and wildtype iPSCs (***Figure 5D-H, Supplemental Figure 7H***). IHC analysis also suggests GLUT1 expression is mislocalized (***Figure 5E***). In contrast, apical NCAD expression was significantly decreased in aRG in GLUT1^P485L^ COs compared to control at day 21 (***Figure 5D-F***). Furthermore, aRG division angle was significantly reduced to a mean of 47.69° in P485L COs, compared to 61.50° in controls, indicating loss of aRG polarity, as seen in GLUT1-deficient aRG (***Figure 5I-K***). Finally, analysis of TBR2+ and NGN2+ cells demonstrated a significant increase in IPs and neurogenic aRG in P485L COs, indicating a shift towards asymmetric neurogenic divisions in aRG harboring the P485L mutation (***Figure 5L-N***). Together, these data suggest that the C-terminal domain-mediated interaction between GLUT1 and NCAD, and appropriate GLUT1 localization at the membrane, are required to maintain NCAD expression at the AJs and promote aRG polarity and maintenance.

## Discussion

Our study identifies a non-canonical role for GLUT1 in regulating apical cell adhesion and aRG organization during human cortical development, extending its function beyond glucose transport. Despite distinct metabolic and transcriptional profiles, SLC2A1+/− and SLC2A1−/− COs exhibited shared defects in aRG adhesion, polarity, and cell fate progression, suggesting that these phenotypes do not simply reflect the magnitude or direction of metabolic perturbation. Together, these data support a model in which GLUT1 has a threshold-dependent metabolic function that becomes apparent only upon complete loss, alongside a dosage-sensitive, non-canonical role in regulating developmental timing.

GLUT1 enrichment at apical AJs, where it interacts with N-CAD, suggests GLUT1 serves as both a structural component of the junction and a local source of glucose during energy-intensive remodeling. Our findings support a model in which polarized GLUT1 functions as an adhesion-linked hub at the apical region of aRG, integrating cell–cell adhesion with intracellular pathways required for progenitor maintenance and developmental timing. In this framework, disruption of GLUT1 dosage or interaction with NCAD destabilizes this platform, leading to altered fate decisions despite preserved metabolic capacity.

Pathogenic variants in GLUT1 impair glucose transport across the BBB, leading to energy deficiency and neurological symptoms. We find that, beyond its established metabolic role, GLUT1 influences cortical development through a cell-intrinsic structural mechanism that directly regulates NCAD and progenitor behavior. Our work supports a recent study showing that a subset of missense GLUT1-DS pathogenic variants disrupts GLUT1 trafficking to the plasma membrane (*33*), supporting the disease relevance of GLUT1 localization and intracellular interactions, and suggesting that pathogenic GLUT1 alterations affect cellular functions beyond glucose transport.

The requirement for the GLUT1 C-terminal PDZ-binding motif suggests that its association with N-CAD is PDZ-dependent. NCAD itself is not a PDZ-domain protein but has been shown to complex with PDZ-domain proteins (*29–31*). Together with the requirement for the GLUT1 C-terminal PDZ motif, this suggests that a PDZ-domain scaffold bridges the GLUT1-NCAD association. GIPC (GLUT1CBP) is the best-characterized PDZ partner of the GLUT1 C-terminus and traffics PDZ ligands as cargo for myosin VI-dependent endosomal transport (*28*), a role consistent with the surface-localization phenotype we observe. Direct assessment of GIPC1 requirement is required, and multi-PDZ scaffolds that can interact with both membrane-bound proteins simultaneously remain a possible mechanism.

Although NCAD has long been recognized as a key regulator of neurodevelopment, CDH2-related neurodevelopmental disorders have only recently been described (*34*, *35*). These disorders share several features with GLUT1-DS, including global developmental delay, intellectual disability, movement abnormalities, and autism spectrum traits. Both conditions also involve seizures and microcephaly (*9*, *34*). Together, these parallels suggest a shared pathogenic axis linking metabolic regulation and cell adhesion. GLUT1 localization at the plasma membrane is tightly regulated to maintain glucose homeostasis, and its expression dynamically responds to intracellular glucose availability (*36*). Similarly, precise control of NCAD surface levels is essential for its role in cell–cell adhesion and tissue integrity (*15*, *17*, *37*). Our findings link GLUT1 regulation to adhesion dynamics and progenitor behavior. These observations raise clinically relevant questions about how systemic metabolic states, including hyper- or hypoglycemia, might modulate NCAD function and cell adhesion in the developing brain.

Recent work on metabolism during neurodevelopment has clearly shown that glucose metabolism directs radial glial fate (*2–4*). Our studies build on these results: complete loss of GLUT1 in aRG leads to glycolytic stress and downregulation of glycolysis gene expression, resulting in severe depletion of aRG by day 35 and a concomitant increase in neurons. Transcriptomic evidence suggests heterozygous loss of *SLC2A1* initiates compensatory mechanisms, however we see an expanded neuronal compartment in heterozygous COs. Interestingly, the oRG-like population is reduced in SLC2A1-deficient COs, suggesting reduced generation of this population. Glycolysis and the pentose phosphate pathway influence oRG generation (*2*). Collectively, our data indicate that aRG are highly adaptable to glycolytic stress, maintaining viability and neurogenic capacity despite marked suppression of glucose metabolism. Instead of undergoing energetic failure, aRG appear to adopt a compensatory metabolic state and prioritize stress resilience. Together, these adaptations likely enable aRG to tolerate sustained glucose limitation while preserving developmental output. Such metabolic flexibility represents an important feature of aRG biology, enabling continued neurogenesis in developmentally dynamic or metabolically constrained environments.

## Limitations of the study

We acknowledge that the supraphysiological concentrations of glucose in our culture medium may compensate for reduced glucose transport and mask metabolic phenotypes in SLC2A1+/- COs. However, it also allows us to examine cellular phenotypes that persist in the absence of overt metabolic stress. Therefore, our findings support a distinction between GLUT1’s metabolic and adhesive properties.

A limitation of our study is the availability of a single heterozygous SLC2A1 clone, which limits our ability to exclude clone-specific effects on heterozygous phenotypes. The concordance of the heterozygous phenotype with the homozygous knockouts across multiple assays supports a dosage-sensitive effect on aRG fate, although validation in additional independent heterozygous clones will be important.

Although IHC readily detected IPs, this population was underrepresented in our scRNA-seq dataset (*EOMES/TBR2*+), likely due to dissociation and capture biases commonly observed in transient progenitor populations (*26*). HES6 inhibits HES1/5 to promote neurogenesis (*27*), and this gene is upregulated in both SLC2A1+/- and SLC2A1-/- RG. Thus, although canonical IP clusters were underrepresented in the scRNA-seq dataset, increased *HES6* expression together with elevated neuronal markers suggests enhanced progression through transient neurogenic progenitor states in both SLC2A1+/- and SLC2A1-/- cycling cells.

## Acknowledgements

We thank the Pearson lab and members of the Ross lab for their critical discussions and input on the manuscript. We thank the Tilgner lab for technical assistance. We thank the Weill Cornell Medicine Proteomics and Metabolomics Core facility and the Weill Cornell Medicine Genomics Resources Core facility for technical assistance and advice. We thank Dr. Teresa Milner and the BMRI Neuroanatomy Electron Microscopy Core facility for assistance and expertise. We also thank Sandra Mojica-Perez, Dr. Wei Niu, Dr. Jack Parent, and Dr. Michael Uhler, and the University of Michigan Human Stem Cell and Gene Editing Core.

## Author Contributions

*Conceptualization:* CAP. *Methodology:* NA, CW, CAP. *Investigation:* NA, NY, IF, CW, BM, CED, AI, SS, RG, CAP. *Data curation:* NA, CW, BM, CAP. *Formal analysis:* NA, NY, BM, CW, CED, IF, CAQ, CAP. *Visualization:* NA, CAQ, CAP. *Resources:* AK, MGA, MER, CAP. *Funding acquisition:* MGA, AK, MER, CAP. *Project administration:* CAP. *Supervision:* MGA, MER, CAP. *Writing – original draft:* CAP. *Writing – review & editing:* NA, BM, MER, CAP.

## Data and Materials Availability

Materials created for this manuscript are available by request to the corresponding author and subject to materials transfer agreements (MTAs). Single-cell RNA-sequencing data, including raw sequencing files and processed datasets, have been deposited in the NCBI Gene Expression Omnibus (GEO). All other raw data files supporting the findings of this study have been deposited in Dryad.

## Supplementary Materials

Materials and Methods.

Figs. S1 to S7.

Tables S1 to S4.

References (1–12).

Data S1 to S5 (separate files).

