## Supplementary material for "A non-metabolic role for the glucose transporter GLUT1 in N-Cadherin-dependent adhesion and fate in human radial glia": Materials and methods and supplemental figures and tables

[*]Corresponding author: cap4010@med.cornell.edu


**The PDF file includes:**

Materials and Methods
References 1-12
Figs. S1 to S7
Tables S1 to S4

**Other Supplementary Materials for this manuscript include the following:**
Data S1 to S5

### ***Materials and Methods.***

#### ***Human tissue.***

Primary tissue samples were obtained and processed following approval 10-05113 by the UCSF Gamete, Embryo and Stem Cell Research Committee (GESCR). Tissue was collected with patient consent for research and in strict observance of legal, institutional, and ethical regulations. All samples were de-identified, and sex information is not available.

#### ***CRISPR/CAS9 Genome Editing.***

The hESCs utilized in this study were generated by the University of Michigan Human Stem Cell and Gene Editing Core. We modified our established CRISPR gene editing protocols (*1*, *2*) to generate *SLC2A1* heterozygous and homozygous knockout (KO) human ESC lines (WA09). The sgRNA was designed using the UCSC Genome Browser on the Human (GRCh38/hg38) assembly (https://genome.ucsc.edu/). The sgRNA sequence is 5’-GTTGACGATACCGGAGCCAA-3’. The gRNA template was assembled using the Precision gRNA Synthesis Kit (ThermoFisher #A29377). We electroporated the ribonucleoprotein (RNP) complex containing guide RNA and TrueCut™ Cas9 Protein v2 (ThermoFisher #A36498) into the WA09 (H9) human embryonic stem cell (hESC) line (WiCell #WB68074) using a Neon transfection electroporation system (ThermoFisher Scientific # MPK5000). To ensure the purity of each heterozygous or homozygous KO cell line, we performed single-cell cloning after CRISPR genome editing (*2*) and selected 5 clones: 2 homozygous, 2 control, and one heterozygous. The primer set to confirm insertions/deletions (indels) is: 5’-AGTTTCTCTTGTCTGGCAGGTC-3’ and 5’-AAGAGCTGAGAAAGTCACAGGG-3’. We validated all genome-edited single-cell clones using both Sanger sequencing through Advanced Genomics Core (University of Michigan) and a CRISPR next-generation sequencing platform at MGH CCIB DNA Core (Massachusetts General Hospital). Editing at the SLC2A1 locus was further evaluated using Synthego ICE (Inference of CRISPR Edits) analysis to estimate insertion/deletion (indel) frequencies and assess the model fit of the inferred editing profiles (***Supplemental Figure 1***). Genome-wide genomic integrity was assessed using a SNP array. No chromosomal abnormalities or other detectable genomic abnormalities were identified in the control, heterozygous, or homozygous clones. We confirmed the pluripotency of genome-edited cell lines by immunostaining each gene-edited clone with the following pluripotent cell markers: OCT3/4, NANOG, SOX2, and SSEA4. Mycoplasma testing was carried out by PCR amplifying ribosomal DNA of mycoplasma using the primer set (5′-TGCACCATCTGTCATTCTGTT-3′ and 5′-GGGAGCAAACAGGATTAGATA-3′). The University of Michigan Human Pluripotent Stem Cell Research Oversight (HPSCRO) committee approved all hESC work. *SLC2A1* mRNA levels were reduced by approximately 40% in the heterozygous and homozygous clones (***Supplemental Figure 1N-O***).

##### *hESC culture and maintenance.*

The Tri-Institutional (Weill Cornell Medicine, Rockefeller University, Memorial Sloan Kettering Cancer Center) Embryonic Stem Cell Research Oversight (ESCRO) Committee approved all hESC work. Human embryonic stem cells (hESCs) were maintained on Matrigel-coated plates in StemFlex media (ThermoFisher #A3349401). We passaged hESCs using ReLeSR (Stem Cell Technologies #100-0483) and froze them in mFreSR (Stem Cell Technologies #05855). We regularly tested cell lines for mycoplasma and maintained them in antibiotic-free media. Isogenic control and P485L variant iPSCs were obtained from the Coriell Institute (GM29054, GM27896). Isogenic and P485L variant iPSCs were cultured in mTeSR (Stem Cell Technologies) on Matrigel-coated plates.

##### *Cerebral organoid generation and culture.*

Cerebral organoids were generated using the Stem Cell Technologies Cerebral Organoid kit (Stem Cell Technologies #08570) (*3*). In brief, when hESCs reached 70-80% confluence, cells were dissociated and replated at 9,000 cells per well in a 96-well U-bottomed ultra-low attachment plate using seeding media. On day 5, organoids were transferred to 24-well ultra-low attachment plates in induction media. On day 7, organoids are embedded in Matrigel and transferred to ultra-low attachment 6-well plates in formation media. On day 10, organoids are transferred to maturation media in Lumox dishes and placed on an orbital shaker. We performed complete media changes every 2-3 days.

##### *EdU proliferation assay.*

The Click-iT™ EdU Cell Proliferation kit for imaging, Alexa Fluor™ 555 dye was used for proliferation assays (ThermoFisher #C10338). On day 14, 10 µM EdU was added to organoid media. After 2 hours, COs were collected and processed for immunohistochemistry. Prior to antibody labeling, EdU label was detected as per the manufacturer’s protocol.

##### ***Immunohistochemistry.***

Cerebral organoids were fixed for 30-60 minutes on ice, depending on size. After three PBS washes, cerebral organoids were transferred to 30% sucrose until they sank at 4°C. Subsequently, COs were washed three times with PBS, mounted, and frozen in OCT. Serial sections were collected at a thickness of 12-16 µm, depending on size. Slides were stored at -80°C. For immunohistochemistry, slides were washed 3 times with PBS and blocked with an antibody buffer (PBS with 0.1% Triton X, 5% HIHS, 0.05% NaAz) for 10 minutes. Antibodies were diluted in antibody buffer at the following concentrations; GLUT1 (rabbit, 1:1000, ThermoFisher #MA5-31960), N-Cadherin (mouse, 1:1000, Cell Signaling Technology #14215), CD31 (rat, 1:500, BD Biosciences #553373), SOX2 (goat, 1:500, R&D Systems #AF2018), β-Catenin (rabbit, Cell Signaling #9561S), Occludin (goat, 1:500, Santa Cruz Biotechnology, #SC-8145), TJP1 (mouse, 1:100, Invitrogen #33-9100), TPX2 (rabbit, 1:1000, Novus #NB500-179) TBR2 (guinea pig, 1:1000, Synaptic Systems 483005), Neurogenin 2 (rabbit, ThermoFisher #PA5-78556), FOXP1 (guinea pig, 1:16,000, gift from Bennett Novitch (*4*, *5*)), CTIP2 (rat, 1:500, Abcam #ab18465), Nanog (1:1000, Cell Signaling, #4893S), Phospho-Histone H3 (rabbit, 1:500, Cell Signaling #9701S). Slides were coverslipped and mounted with Prolong Gold (ThermoFisher #P36930).

##### ***Mouse husbandry and tissue collection.***

C57BL6 wildtype mice were maintained following Weill Cornell College of Medicine’s Animal Research Committee’s husbandry guidelines. All experiments were conducted in accordance with relevant NIH guidelines and regulations related to the Care and Use of Laboratory Animals. Animal procedures were performed according to protocols approved by the Research Animal Resource Center at Weill Cornell College of Medicine. Embryonic brains (E13.5) were collected and fixed overnight in 4% paraformaldehyde. Following cryopreservation in 30% sucrose, brains were mounted in OCT, and 20 µm sections were used for subsequent RNAScope analysis.

##### ***RNA Scope.***

RNA Scope was carried out as per the manufacturer’s protocol for mouse tissue. For COs, we performed the target retrieval step at 75℃ for 2 minutes and diluted Protease III 1:15. We used Opal 520, 570, and 690 dyes to detect expression. Probes used: Mm-Slc2a1 #458671; Mm-Slc2a3 #352589; Hs-SLC2A1-C2 #423141-C2; Hs-SLC2A3-O1 #835531.

##### ***Sendai virus labeling.***

On day 6 of the cerebral organoid differentiation protocol, CytoTune EmGFP Sendai Fluorescence Reporter (1:1000, ThermoFisher #A16519, *6*) was added to the culture medium. On days 10 and 14, we mounted cerebral organoids for live imaging. Images were processed using Imaris Software.

##### ***Viral rescue assays.***

Individual COs were transferred to one well of a 96-well plate in 100 µL maturation media with either Ad-CMV-eGFP (Vector Biolabs #1060, 1:1000 or Ad-CMV-human N-Cadherin-IRES-eGFP (Vector Biolabs, custom-made, 1:500) adenoviruses at day 18 for 2 hours. After 2 hours, COs are transferred back to Lumox dishes in maturation media and collected at day 21 for IHC analysis.

##### ***Western blot analysis.***

We collected cerebral organoids at day 14 and 21 and washed them three times with cold PBS. We stored tissue at -80℃ until all samples were collected. We used at least three organoids per genotype for each western blot analysis. Triplicate analyses were performed for each western blot. Cerebral organoids were lysed with RIPA buffer plus protease inhibitors on ice for 30 minutes. Protein concentration was determined using the BCA kit and normalized to 1µg/ml with RIPA buffer. Lysates were incubated at 37℃ for 7 minutes and then separated with a 4-12% gradient gel. Subsequently, the samples were transferred onto a PVDF membrane. The membrane was blocked with 1% BSA in TBST and blotted with target antibody at 4℃ overnight. Antibodies used: GLUT1 (1:200, Santa Cruz Biotech #sc-377228), N-Cadherin (1:2000, Proteintech #22018-1-AP), GLUT3 (1:1000, Invitrogen #MA5-32697), AMPK alpha (1:1000, Cell Signaling Technologies #2532), phospho-AMPK alpha (Thr172) (1:1000, Cell Signaling Technologies

#2535), HSP90 (1:1000, Proteintech #60318-1-Ig), alpha Tubulin (1:2000, Proteintech #6603101-Ig), beta Actin (1:2000, Proteintech #66009-1-Ig).

##### ***Immunoprecipitation.***

Confluent cells were lysed with 1% IGEPAL CA-630 lysis buffer containing protease inhibitors and protein phosphatase inhibitors, plus 100 µM ZnSO4, on ice for 30 minutes. Lysates were clarified at 1000 g for 20 minutes at 4℃. Lysates and 10 µL of GLUT1 antibody (sc-377228 AC, Santa Cruz Biotechnology) were incubated for 2 hours at 4℃. Beads were pelleted at 3000g for 1 minute. Supernatants were used as protein input. Beads were washed with lysis buffer three times for five minutes and eluted with 25 µL elution buffer (lysis buffer, 4X sample buffer, and 50 mM DTT) at 37℃ for 10 minutes. Eluted proteins were loaded onto an SDS-PAGE gel (9% or 6%) and then transferred onto a PVDF membrane. The membrane was blocked with 1% BSA and blotted with GLUT1 or N-Cadherin antibody at 4℃ overnight. The membrane was developed with Immobilon Forte Western HRP substrate (Millipore Sigma #WBLUF0500). Antibodies used: GLUT1 Polyclonal antibody, 1:2000, 21829-1-AP, Proteintech; N-Cadherin 1:2000, Proteintech #22018-1-AP.

##### ***Glycosylation assay.***

For each reaction, 15 µl of CO lysates were mixed with the glycosidase and its reaction buffer to a final volume of 20 µl. For PNGase, 1 µl of PNGase F, 2 µl 10X GlycoBuffer 2, and 2 µl lysis buffer were mixed. For Endo H, 2 µl Endo H, 2 µl GlycoBuffer 3, and 1 µl lysis buffer were mixed. For Protein Deglycosylation Mix II, 2 µl Protein Deglycosylaton Mx II, 2 µl 10X Deglycosylation Mix Buffer 1, and 1 µl lysis buffer were mixed. Reactions were initiated at 25 °C and incubated at 30 °C for 1 hour. Non-treated control lystates were processed in parallel without enzyme. The reactions were stopped with 4X Sample buffer plus 50 mM DTT. For the non-treated controls, 13 µl of the cell lysates were mixed with 4× sample buffer plus 50 mM DTT. The mixtures were incubated at 30 °C for 7 min. 15 µl of each mixture were loaded into each lane of a 6% SDS-PAGE gel. The proteins were transferred onto a PVDF membrane. The membrane was blocked with 5% nonfat milk and blotted with N-Cadherin polyclonal antibody (1:2000, #22018-1-AP, Proteintech) at 4 °C overnight. The membrane was developed with in-house ECL substrate. The membrane was then stripped and re-blotted with HSP90 monoclonal antibody (1:2000, #60318-1-Ig, Proteintech) as a loading control and developed with in-house ECL substrate.

##### ***GLUT1 variant analysis.***

HEK293T cells were plated at $1 \times 10^5$ cells per 100 mm dish. The next day, cells were co-transfected with pPB-TRE-CDH2-Myc, pPB-CAG-Neo, pPB-CAG-TetON, and pCAG-PBase using PEI. Forty-eight hours after transfection, cells were selected with 1 mg/mL G418 for approximately 7–14 days until single colonies formed. Colonies were maintained in 100 µg/mL G418 until large enough to be picked and transferred into 24-well plates. Clones were screened by Western blotting for CDH2-Myc expression. Positive clones were expanded, frozen down, and used for subsequent experiments.

HEK293T TRE-CDH2-Myc stable cells were plated in 6-well plates at $1 \times 10^6$ cells/well. The next day, cells were transfected with 1 µg GLUT1 plasmid DNA in pRK-SK-3×V5 using PEI. After transfection, TRE-CDH2-Myc expression was induced with 1 µg/mL doxycycline in DMEM (45000-304, VWR) supplemented with 10% FBS and penicillin/streptomycin. Twenty-four hours later, media was replaced with low-glucose DMEM (11885092, ThermoFisher Scientific) containing 10% FBS, penicillin/streptomycin, and 1 µg/mL doxycycline overnight. Cells were lysed in 300 µL ice-cold 1% IGEPAL CA-630 lysis buffer (150 mM NaCl, 50 mM Tris-Cl pH 7.5, 1% IGEPAL CA-630, 10% glycerol, 1 mM $CaCl2$) supplemented with 10 mM 2-mercaptoethanol, Pierce protease and phosphatase inhibitor mini tablets (A32959, ThermoFisher Scientific), and 2 U DNase (M0303L, NEB) for 30 min at 4°C. Lysates were clarified at 1,000 × g for 10 min at 4°C. A 26 µL aliquot of clarified lysate was saved as input. The remaining lysate was incubated with anti-V5 affinity gel (B23502, Biotool) for 2 hours at 4°C. Beads were washed with lysis buffer and eluted in 25 µL elution buffer (lysis buffer + 4× sample buffer + 50 mM DTT) at 37°C for 5 min. Eluted proteins were analyzed by NuPAGE Bis-Tris Midi gels (8% for CDH2-Myc; 10% for GLUT1-V5), transferred to PVDF, and analyzed by Western blotting. MYC tag Polyclonal antibody (1:1 000, 16286-1-AP, Proteintech), Alpha Tubulin Monoclonal antibody (1:2 000, 66031-1-Ig, Proteintech), V5-Tag (D3H8Q) Rabbit Monoclonal Antibody (1:2000, #13202, Cell Signaling Technology).

| Construct | Primer(s) | Cloning sites / source |
| --- | --- | --- |
| **pcDNA3-FLAG-CDH2** | | Source: GenScript OHu24872, Homo sapiens CDH2 transcript variant 1; restriction sites not specified |
| **pRK-CDH2-Myc** | F: 5'-ACTAGTGGCGGCCGCACCATGTGCCGGATAGCGGGAG-3';R: 5'-ATCCTTGGATCCGTCATCACCTCCACCATACATG-3' | Cloning sites not specified; vector: pRK-Myc |
| **pRK-Myc-C** | | Modified from pRK5 |
| **pRK-SK-3×V5-N** | | Modified from pRK5 |
| **pPB-TRE-CDH2-Myc** | F:5'-CGCACCATGTGCCGGATAGCGGGA-3'; R: 5'-GAGCTTGGCCGCCATGGCCCAACGCGGCCGCTGCAGCTT-3' | EcoRI/blunt + NotI into pTRE |
| **pQCXIP-GLUT1-3×FLAG** | | Source: Addgene cat. #200094 |
| **pBluescript II SK-GLUT1-P485L** | F:5'-AAGACACCCGAGGAGCTGTTCCATCTCCTGGGGGCTGATTC-3;R:5'-AAGACACCCGAGGAGCTGTTCCATCTCCTGGGGGCTGATTC-3' | Site-directed mutagenesis; template: pBluescript II SK-GLUT1 |
| **pQCXIP-GLUT1-P485L** | F:5'-CGCGGTGGCGGCCGCATGGAGCC-3';R:5'-CCGGGGGATCCTCACACTTGGGAATCAGCCCCCAG-3' | NotI/BamHI into pQCXIP; template: pBluescript II SK-GLUT1-P485L |
| **pQCXIP-GLUT1** | F:5'-CGCGGTGGCGGCCGCATGGAGCC-3';R:5'-CCGGGGGATCCTCACACTTGGGAATCAGCCCCCAG-3' | NotI/BamHI into pQCXIP; template: pBluescript II SK-GLUT1 |
| **pRK-SK-3×V5-N-GLUT1** | F:5'-CGCGGTGGCGGCCGCATGGAGCC-3';R: 5'-CCGGGGGATCCTCACACTTGGGAATCAGCCCCCAG-3' | NotI/BamHI into pRK-SK-3×V5-N; template: pBluescript II SK-GLUT1 |
| **pRK-SK-3×V5-N-GLUT1-P485L** | F:5'-CGCGGTGGCGGCCGCATGGAGCC-3';R: 5'-CCGGGGGATCCTCACACTTGGGAATCAGCCCCCAG-3' | NotI/BamHI into pRK-SK-3×V5-N; template: pBluescript II SK-GLUT1-P485L |

| | | |
|---|---|---|
| **pQCXIP-GLUT1-Δ** | F:5'-CGCGGTGGCGGCCGCATGGAGCC-3';R: 5'-ATGCATGGATCCTCAAGCCCCCAGGGGATGGAACAGCTCC-3' | NotI/BamHI into pQCXIP; template: pBluescript II SK-GLUT1 |
| **pRK-SK-3×V5-N-GLUT1-Δ** | F:5'-CGCGGTGGCGGCCGCATGGAGCC-3';R: 5'-ATGCATGGATCCTCAAGCCCCCAGGGGATGGAACAGCTCC-3' | NotI/BamHI into pRK-SK-3×V5-N; template listed as pBluescript II SK-GLUT1 |

##### ***Liquid Chromatography Mass Spectrometry.***

We washed cerebral organoids at days 14 and 21 three times with cold 1X PBS and weighed them before storing at -80℃ until all batches were collected. The Weill Cornell Medicine Proteomics Core processed the samples. At least 10mg of tissue per sample was used. Samples were normalized to tissue weight.

##### ***Statistical analysis of LCMS data.***

Peak intensities of 14 metabolites were analyzed. Zero values (20 of 700) were replaced with the minimum positive intensity of the same metabolite within the same experiment and time point, and intensities were log2-transformed. The two experiments were integrated with ComBat (sva package), with genotype and timepoint as covariates; genotype composition was identical in both experiments. Log2 fold change was calculated for each sample relative to the mean of the wild-type samples from the same experiment and timepoint. For each metabolite and timepoint, wild type ($n = 10$), $SLC2A1^{+/-}$ ($n = 5$) and $SLC2A1^{-/-}$ ($n = 10$, two clones) were compared by one-way ANOVA on batch-corrected log2 intensities, followed by Tukey’s HSD test against wild type. ANOVA P values were adjusted across 28 tests (Benjamini–Hochberg), and Tukey comparisons are marked when the adjusted ANOVA P was below 0.05. Batch correction was evaluated by principal component analysis of 156 metabolites detected in at least 50% of samples, before and after ComBat, and by PERMANOVA. Genotype effects were tested by PERMANOVA on ComBat-corrected data, across all samples after removing batch × day means and within each day, with 4,999 permutations of genotype labels within batch × day groups. Analyses were performed in R 4.3.3.

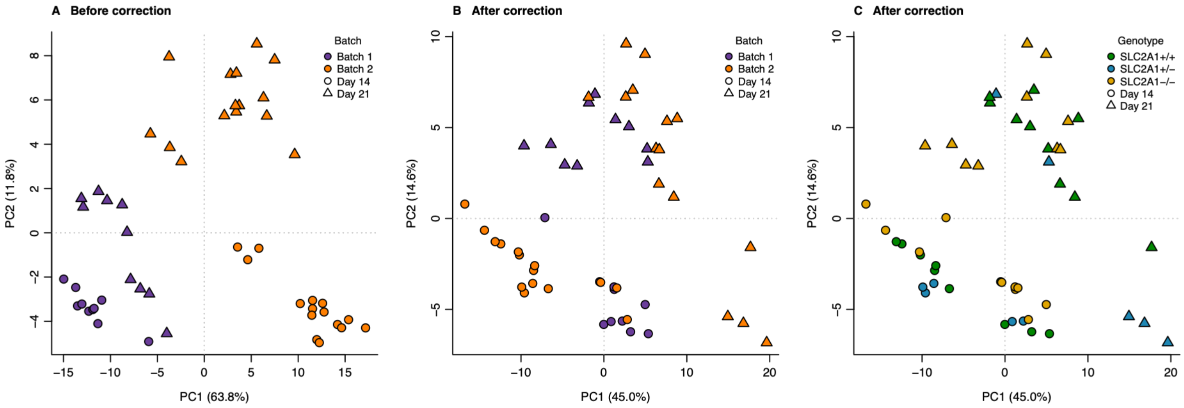


Principal component analysis of 50 samples (156 metabolites detected in at least 50% of samples; auto-scaled log2 intensities) before (A) and after (B, C) ComBat correction. Samples are colored by batch (A, B) or genotype (C); circles, Day 14; triangles, Day 21. Batch explained 49.5% of the variance before correction and 0.2% after (PERMANOVA, 999 permutations; $P = 0.001$ and $P = 1.0$). After correction, samples separate mainly by day ($R^2 = 22\%$, $P = 0.001$), and genotype explains 15% of the remaining variance ($P < 0.001$).

##### ***Biotinylation assay.***

HeLa cells were plated into 60mm Petri dishes. The cells were transfected with GLUT1 and its variant cDNA in pQXCIP vector with PEI (*7*). Forty-eight hours later, the cells were used for a surface protein biotinylation assay with Pierce™ Cell Surface Biotinylation and Isolation Kit (A44390, ThermoFisher), according to the manufacturer’s protocol. The isolated protein was loaded onto a 9% SDS-PAGE gel and Western blotted using a GLUT1 Polyclonal antibody (1:10,000, 21829-1-AP, Proteintech). The cell-surface transferrin receptor was used as an internal control.

##### ***RNA extraction and cDNA synthesis.***

Cerebral organoids were collected and homogenized in 350 µL of Qiazol. Samples were stored at -80. RNA was extracted using Qiagen RNAeasy kit (Qiagen #74104). cDNA was generated using the Invitrogen SuperScriptIV VILO Master mix kit (Invitrogen #11756050). Three batches of cerebral organoids per experiment were used in all RT-qPCR analyses.

##### ***RT-qPCR.***

Reverse transcriptase quantitative PCR (RT-qPCR) was performed using the PowerTrack SYBR green master mix (ThermoFisher #A46109). Samples were run on a ThermoFisher QuantStudio 5 RT-PCR system. Primers for the 3’ UTR of each gene of interest were designed using Primer3Plus (https://www.primer3plus.com/index.html). We determined log2-fold change by normalizing the delta-delta CT to the internal reference gene *ACTB*. Outliers were identified and excluded from analyses when values fell outside the expected distribution of biological replicates.

| **Gene** | **Forward primer** | **Reverse primer** |
| --- | --- | --- |
| *SLC2A1* | atgccgatttggttcctgtg | ttttctgagtgcctgctgtg |
| *SLC2A3* | tttcctggacatcctcttctgc | aagttgtcatgtgccaagcg |
| *SLC2A4* | ttctcagtgggacaaaccagag | tgcgtggcaagaattcagtg |
| *CDH1* | aaagtgctgcagccaaagac | ttgccaggctcaatgacaag |
| *CDH2* | tgacactggtggcactactaag | gaggcaaagctgttgtcagaag |
| *ACTB* | gcatcccccaaagttcacaatg | agagaagtggggtggcttttag |
| *HK2* | ttggcttttgcttggcagag | tcttaatagggccaagctcagc |
| *DDIT4* | cagagacgactgaacttttggg | tgcctcagttttccaaccac |

##### *Collection of cerebral organoids for sequencing.*

3 SLC2A1+/+#1, 3 SLC2A1+/- and 3 SLC2A1-/-#1 cerebral organoids were collected at day 21 and day 35. Pooled organoids were incubated with papain, as per the instructions (Worthington, #LK003160), for 20 minutes at 37℃ with periodic agitation. After incubation, organoids were mechanically triturated using polished Pasteur pipets of decreasing sizes to minimize cell death. The solution was then filtered using a 30 µm filter pre-wetted with Neurobasal. We performed two additional washes to maximize flow-through. Cells were spun down at 300 *g* for 5 minutes at room temperature. Media was aspirated, and supernatant was resuspended in prepared ovomucoid inhibitor (Worthington, #LK003160). Cells were spun down at 300 *g* for 5 minutes at room temperature. Inhibitor was aspirated, and cells were resuspended in 610 µl PBS. 10 µl was resuspended with 10 µl of Trypan blue for cell counting (Countess II FL, Invitrogen). Cells were

aliquoted at 3 million cells/ml after achieving 90%+ viability. Aliquots were kept on ice for 30 minutes. 100% Methanol pre-chilled at -20℃ was added dropwise to lightly vortexed cells to reach a final concentration of 80%. Cells were then incubated on ice for 30 minutes before being stored at -80℃.

##### ***Sample Preparation.***

After collecting all time points, cells were thawed at -20℃ for 1 hour, from -80℃, before moving to ice for 1 hour to maximize cell integrity. Cells were pelleted at 500 g for 5 minutes at 4℃, followed by gentle removal of methanol. 2.5 mL of Rehydration Buffer (2170 µL RNase-free water, 250 µl 10x PBS, 62.5 µl Superase Inhibitor, 20 µl 50 mg/ml BSA per sample) was added gently without resuspension, followed by a repeated spin. A second wash was done with gentle resuspension, followed by a repeated spin. Buffer was aspirated and cells were resuspended in 155 µl of cold rehydration buffer. Cell count was obtained using 5 µl of cells and 5 µl of trypan blue. Cell suspension containing 1000-1400 cells/ µl was loaded onto a Chromium GEM-X Single Cell 3’ Chip Kit v4 and processed in the Chromium X/iX controller with a targeted cell recovery of 20,000 cells.

##### ***10× Genomics 3′ library construction and short-read sequencing.***

10× Genomics 3′ gene expression libraries were prepared using the Chromium GEM-X Single Cell 3′ Reagent Kits v4 (10× Genomics, PN-1000691) according to the manufacturer's instructions from the single-cell suspension generated in the RNA extraction and cDNA synthesis step. The quality of the cDNA library was checked using an Agilent High Sensitivity D5000 kit on an Agilent 4200 Tapestation. Libraries were sequenced on an Illumina NovaSeq X Plus using the following read configuration: 28 cycles for Read 1, 10 cycles for the i7 index, 10 cycles for the i5 index, and 90 cycles for Read 2. Sequencing was performed by the Genomics Resource Core Facility at Weill Cornell Medicine.

##### ***Data processing for single-cell short-read analysis.***

Raw Illumina sequencing data were processed using the 10× Genomics Cell Ranger pipeline (v10.0.0) and aligned to the human reference genome (GRCh38, Ensembl release 110; refdatagex-GRCh38-110) to generate single-cell gene expression count matrices. Downstream analyses were performed in Seurat (v5.4.0). For all six samples, cells with 500–9,000 detected genes, 1,000–60,000 UMIs, and <12% mitochondrial gene expression were retained. Putative doublets were identified and removed using DoubletFinder (v2.0.6) with an expected multiplet rate of 1.6%. After quality control, we retained 18,058, 18,958, and 17,530 cells for Control #1, SLC2A1+/−, and SLC2A1−/− #1 at day 21, respectively, and 14,616, 14,255, and 17,870 cells at day 35. Gene expression counts were log-normalized and scaled to 10,000 counts per cell. Highly variable genes were identified, and the data were scaled before principal component analysis (PCA) using the top 30 principal components. The six datasets were merged into a single Seurat object without batch-effect correction. Cells were clustered using the Louvain algorithm (resolution = 0.6), and Uniform Manifold Approximation and Projection (UMAP) was performed for nonlinear dimensionality reduction and visualization.

##### ***Transmission Electron Microscopy.***

Day 21 cerebral organoids were processed for transmission electron microscopy (TEM) as previously described(*8*). Briefly, organoids were fixed overnight at 4°C in 3.75% acrolein and 2% paraformaldehyde in 0.1 M phosphate buffer (PB; pH 7.4), rinsed in PB, dehydrated through a graded ethanol series, and embedded in Epon-812 resin. Ultrathin sections (~70 nm thick) were cut on a Leica UTC ultratome and collected on 400 mesh thin-bar copper grids (T400-Cu, EMS). The sections were counterstained with Uranylless™ (catalog #22409, EMS) and lead citrate (Catalog #22410 EMS). Images were taken on Hitachi HT7800 transmission electron microscope, both equipped with an Advanced Microscopy Techniques digital camera (Danvers, MA)

For quantitative analysis, ventricular structures containing aRG were identified morphologically. Three ventricular regions were sampled per organoid, and approximately five TEM fields per ventricle were acquired from the aRG cell-cell interfaces. More than 20 cell-cell interfaces were quantified per organoid. Intercellular distance was quantified using Fiji/ImageJ. Images were calibrated to the corresponding scale bar, and only cell-cell interfaces with clearly resolved opposing plasma membranes were included in the analysis. At each interface, intercellular distance was measured perpendicular to the adjacent plasma membranes at evenly spaced positions spanning the cell-cell contact. The median of these measurements was used as the representative intercellular distance for each contact. Three organoids per genotype were analyzed.

##### *In silico variant analysis.*

The structural model of human GLUT1 (UniProt P11166) was obtained from the AlphaFold Protein Structure Database (entry AF-P11166-F1, model version 6) and converted from mmCIF to PDB format using Gemmi v0.7.5 (*9–11*). The predicted local distance difference test (pLDDT) score, stored in the B-factor column of the model, was 36 at residue P485L, indicating low model confidence in the C-terminal cytoplasmic region; this is consistent with the predicted disorder of this segment and is considered in the interpretation of all predictions.

The effect of the P485L substitution on protein stability and flexibility was predicted using DynaMut (*12*), which combined normal mode analysis with graph-based signatures. The AlphaFold model was uploaded as the wildtype structure and the P485L substitution was submitted as a single mutation on chain A. DynaMut was used to calculate the predicted change in folding free energy (Δ-ΔG) and, via the Elastic Network Contact Model (ENCoM), the per residue change in vibrational entropy between wildtype and mutant (Δ-Δ_Vib, kcal/mol/K), where positive values indicated increased flexibility. Per-residue Δ-ΔS values were exported and plotted for residues 473-492, all residues outside this window were zero (***Supplemental Figure 6***).

##### *Image acquisition.*

Images were acquired using an Andor Dragonfly200 spinning disk confocal microscope and processed with Fusion and Imaris software. Within each experiment, we used identical settings.

##### *Quantification of immunohistochemical analyses.*

ImageJ software was used to measure the angle of division. Angle of division relative to the TJP1+ luminal surface was quantified. Three batches of organoids were analyzed per genotype, and four to five organoids per batch per genotype were included in the analysis. All data points were normalized as percent control (using SLC2A1+/+#1 as control).

Colocalization and fluorescence intensity were quantified using ImageJ. Background levels were removed to normalize measurements. Three batches of organoids were analyzed per genotype, and four to five organoids per batch per genotype were included in the analysis. All data points were normalized to percent control (using SLC2A1+/+#1 as control).

Representative images in the figures were processed identically in Photoshop. Cells were counted using ImageJ or Photoshop and calculated as a percentage of marker+ cells per DAPI+ cells. We analyzed three batches of organoids per genotype and included more than 4 organoids per batch per genotype. All data points were normalized as percent control (using SLC2A1+/+#1 as control).

#### ***Statistical Analyses.***

N numbers and statistical analyses for each figure are included in the figure legends. GraphPad Prism software was used to determine the normality of each dataset, and the appropriate parametric test was applied. Significance was assumed when $p<0.05$. Statistical test results are presented in each figure. All data are presented as mean ±SEM.

#### ***Supplemental References.***



Supplemental Figure 1

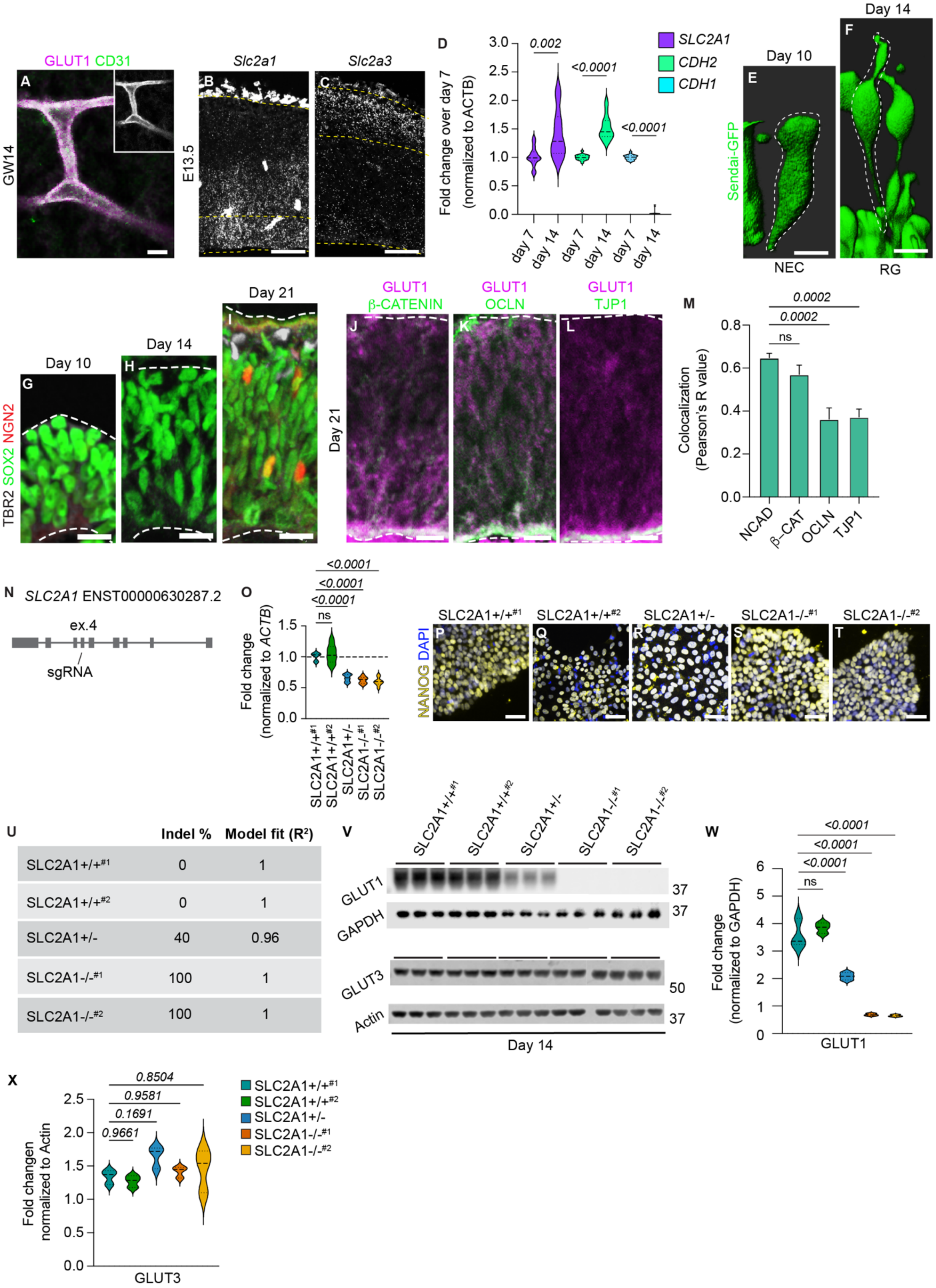


**U**

| | Indel % | Model fit ($R^2$) |
| --- | --- | --- |
| SLC2A1+/+$^{\#1}$ | 0 | 1 |
| SLC2A1+/+$^{\#2}$ | 0 | 1 |
| SLC2A1+/- | 40 | 0.96 |
| SLC2A1-/-$^{\#1}$ | 100 | 1 |
| SLC2A1-/-$^{\#2}$ | 100 | 1 |

**Fig. S1. Related to Figure 1 and 2.**

(**A**) Immunohistochemical analysis of GLUT1 and CD31 in gestational week (GW) human fetal cortex. Inset is GLUT1 only. (**B-C**) RNA Scope analysis of SLC2A1 and SLC2A3 expression in mouse embryonic day 13.5 cortex. Yellow dashed lines demarcate the ventricular zone (B) and cortical plate (C). (**D**) RT-qPCR quantification of *SLC2A1, Cadherin 1,* and *Cadherin 2* in day 7 and day 14 cerebral organoids. (**E-F**) Sendai virus-labeled cells lining the ventricular zone at day 10 and day 14. (**G-I**) Immunohistochemical analysis of TBR2, SOX2, and NGN2 at days 10, 14, and 21 in control cerebral organoids. (**J-L**) Immunohistochemical analysis of GLUT1, β-CATENIN, OCLN, and TJP1 in control cerebral organoids at day 21. (**M**) Quantification of colocalization (Pearson’s R value) between GLUT1 and NCAD, β-CAT, OCLN, TJP1. (**N**) Schematic of *SLC2A1* gene and sgRNA targeting. (**O**) Quantification of RT-PCR analysis of *SLC2A1* expression in control, SLC2A1+/- and SLC2A1-/- hESCs. (**P-T**) Immunohistochemical analysis of NANOG in control, SLC2A1+/- and SLC2A1-/- hESCs. (**U**) Synthego ICE analysis of SLC2A1 clones utilized in this study. (**V**) Western blot analysis of GLUT1 and GLUT3 abundance in control, SLC2A1+/- and SLC2A1-/- cerebral organoids at day 14. (**W-X**) Quantification of GLUT1 and GLUT3 protein abundance in control, SLC2A1+/- and SLC2A1-/- cerebral organoids at day 14. *Student’s t-test (D), One-way ANOVA (M, O, W, X), n=3 batch differentiations. Scale bars: A, E-L 10 µm, B-C 50 µm, P-T 20 µm. Error bars represent mean ±SEM.*

Supplemental Figure 2

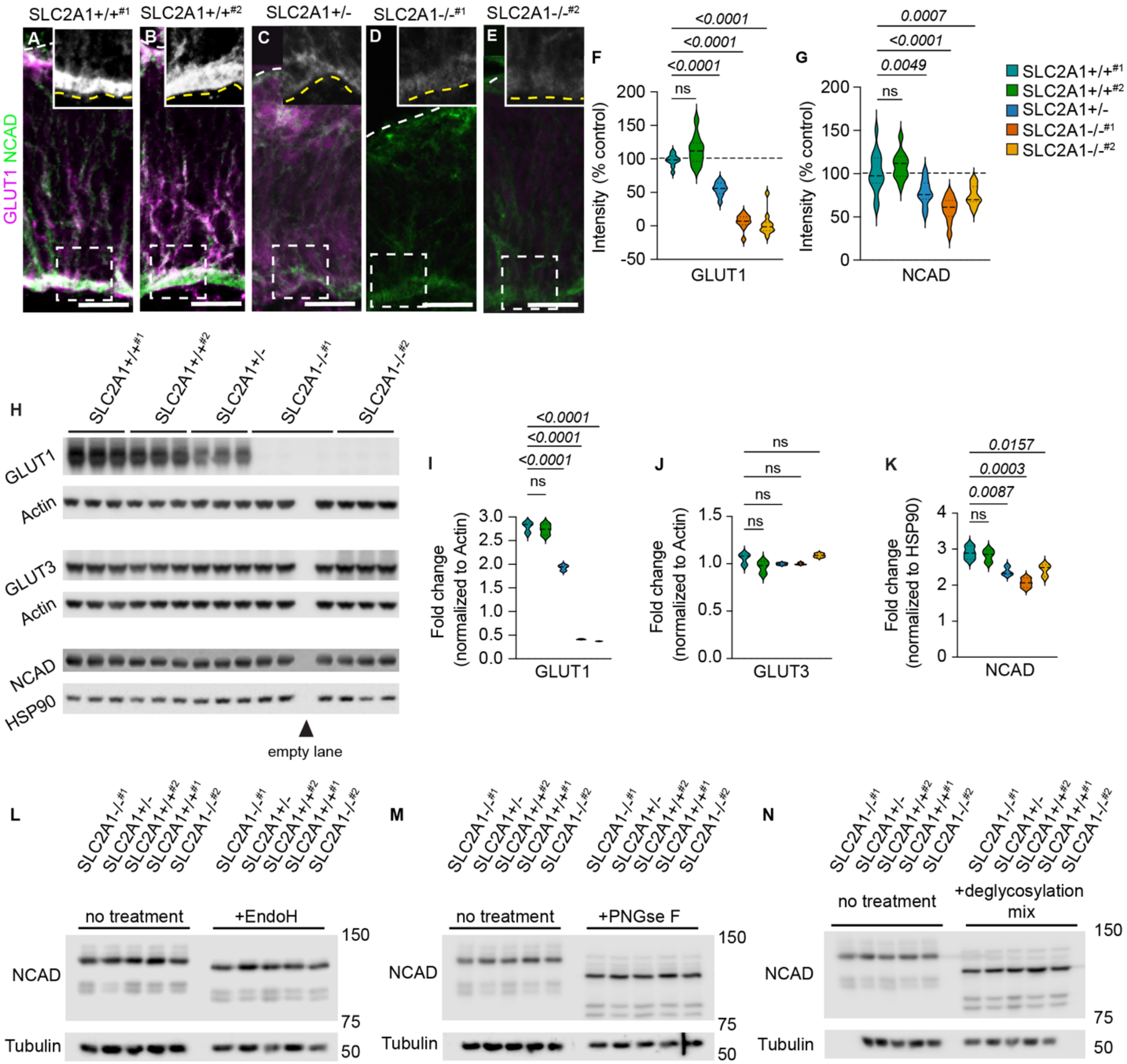


**Fig. S2. Related to Figure 2.**

(**A-E**) Immunohistochemical analysis of GLUT1 and NCAD in control, SLC2A1+/- and SLC2A1-/- cerebral organoids at day 21. (**F-G**) Quantification of GLUT1 and NCAD intensity in control, SLC2A1+/- and SLC2A1-/- cerebral organoids at day 21. (**H**) Western blot analysis of GLUT1, GLUT3, and NCAD in control, SLC2A1+/- and SLC2A1-/- cerebral organoids at day 21. (**I-K**) Quantification of GLUT1, GLUT3, and NCAD abundance in control, SLC2A1+/- and SLC2A1-/- cerebral organoids at day 21. (**L-N**) *N*- and *O*-linked glycosylation analysis of NCAD in control, SLC2A1+/- and SLC2A1-/- cerebral organoids at day 14. *One-way ANOVA, n=3 batch differentiations. Scale bars: E- I, 10 µm. Dashed line in violin plots represents mean ±SEM.*

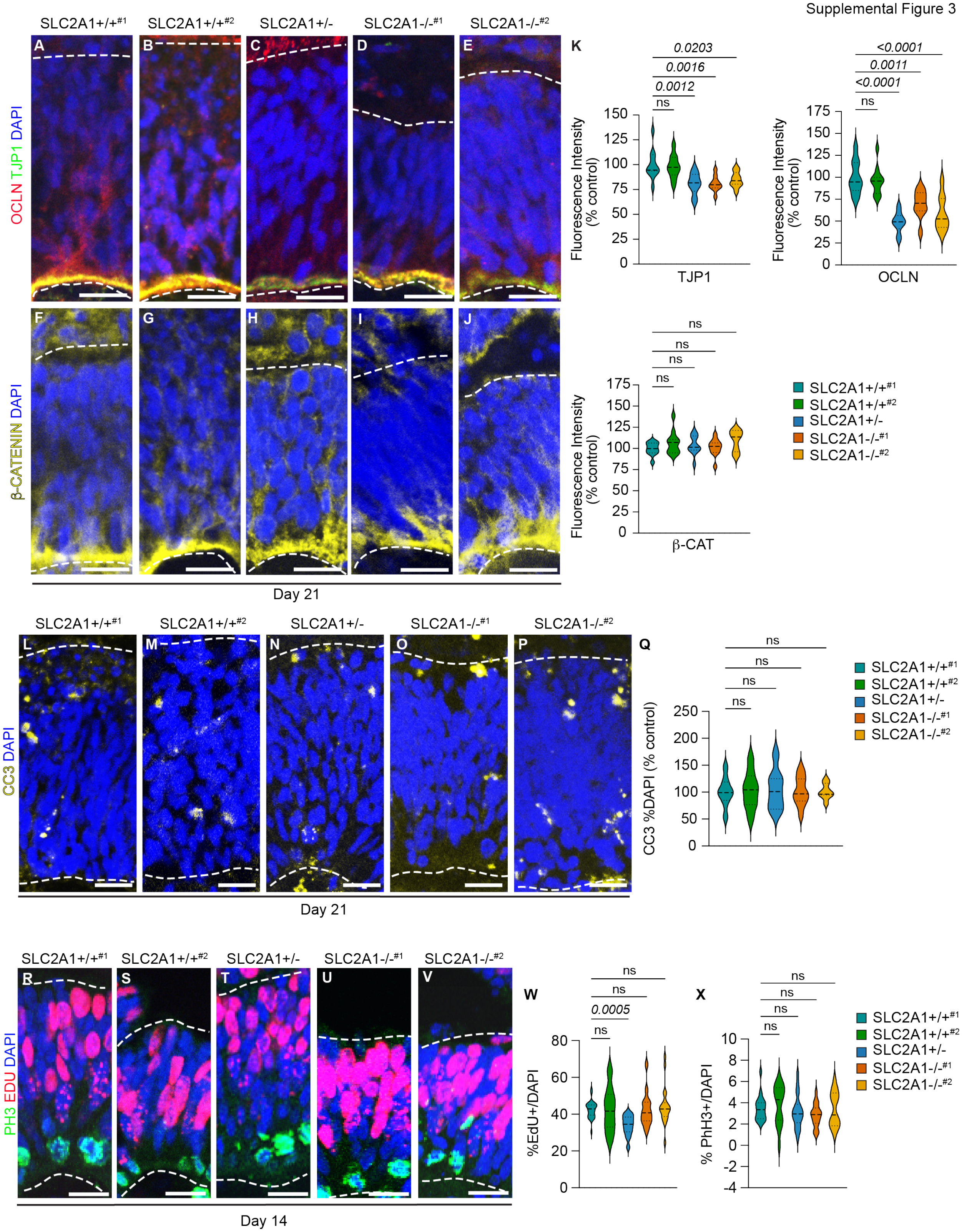


**Fig. S3. Related to Figure 2.**

(**A-J**) Immunohistochemical analysis of OCLN, TJP1, and β-CAT in control, SLC2A1+/- and SLC2A1-/- cerebral organoids at day 21. (**K**) Quantification of OCLN, TJP1 and B-CAT intensity in control, SLC2A1+/- and SLC2A1-/- cerebral organoids at day 21. (**L-P**) Immunohistochemical analysis of cleaved Caspase 3 in control, SLC2A1+/- and SLC2A1-/- cerebral organoids at day 21. (**Q**) Quantification of the proportion of cleaved Caspase 3+ cells in control, SLC2A1+/- and SLC2A1-/- cerebral organoids at day 21. (**R-V**) Immunohistochemical analysis of phospho-Histone H3 (PH3) and EdU in control, SLC2A1+/- and SLC2A1-/- cerebral organoids at day 14. (**W-X**) Quantification of the proportion of EdU+ and PH3+ cells in control, SLC2A1+/- and SLC2A1-/- cerebral organoids at day 14. *One-way ANOVA, n=3 batch differentiations. Scale bars: A-J 20 µm, L-P 10 µm, S-W 10 µm. Dashed line in violin plots represents mean ±SEM.*

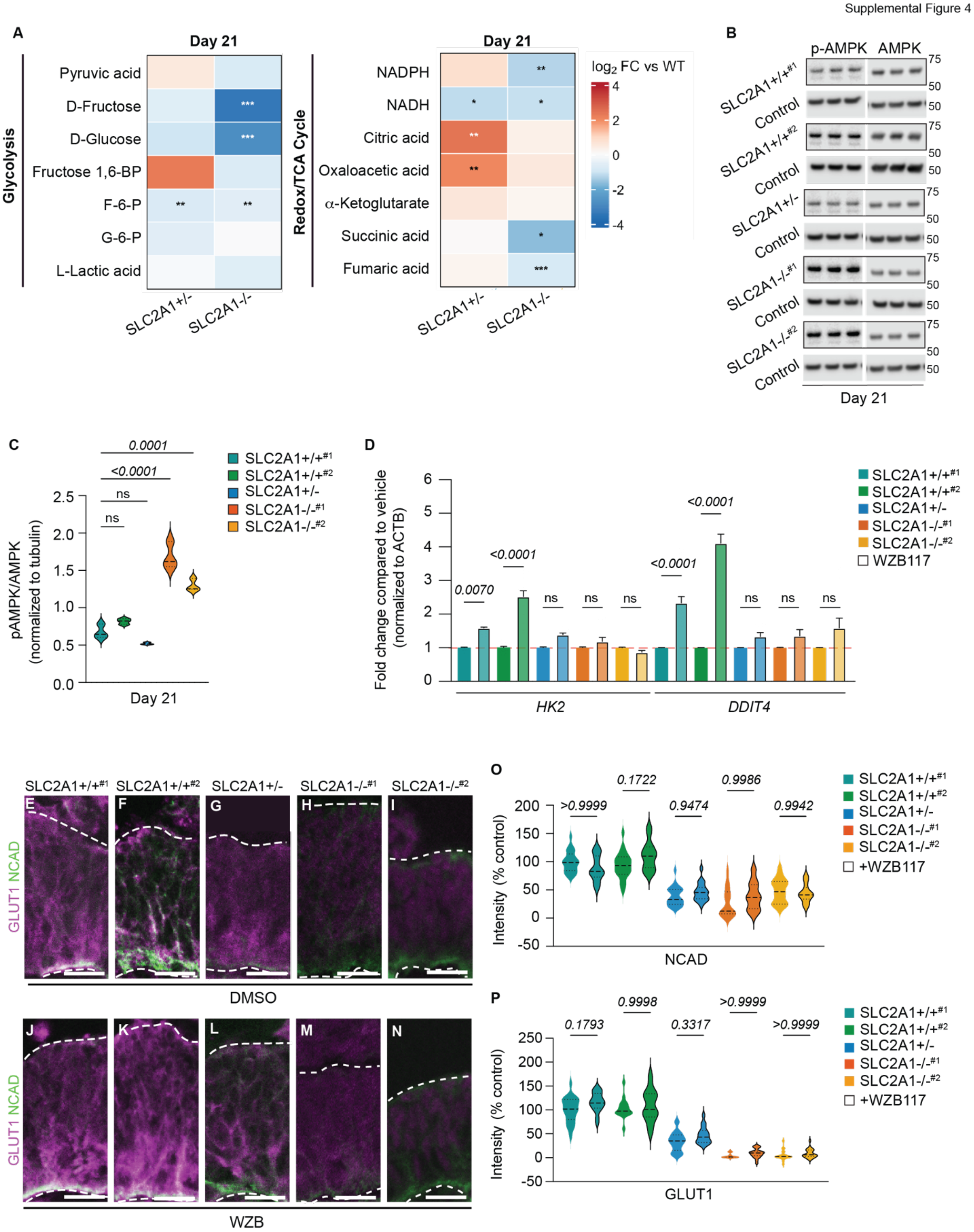


**Fig. S4. Related to Figure 3.**

(**A**) Mass Spectrometry analysis comparing log2fold change over control of glycolytic and TCA cycle intermediates in SLC2A1+/- and SLC2A1-/- COs at day 21. (**B**) Western blot analysis of phosphorylated AMPK (pAMPK) and AMPK levels in control, SLC2A1+/- and SLC2A1-/- COs at day 21. (**C**) Quantification of the pAMPK/AMPK ratio in control, SLC2A1+/- and SLC2A1-/- COs at day 21. (**D**) Quantification of RT-qPCR analysis of *HK2* and *DDIT4* fold change in control, SLC2A1+/- and SLC2A1-/- COs treated with WZB117 compared to vehicle-treated within genotype. The red line demarcates no change. (**E-N**) Immunohistochemical analysis of GLUT1 and NCAD in control, SLC2A1+/- and SLC2A1-/- COs at day 14 after 24-hour treatment with vehicle or WZB117. (**O-P**) Quantification of NCAD and GLUT1 intensity at the apical surface of control, SLC2A1+/- and SLC2A1-/- COs at day 14 after 24-hour treatment with vehicle or WZB117. *A: One-way ANOVA with Tukey’s post hoc test versus control (ANOVA P values adjusted across metabolites and time points, Benjamini–Hochberg;* $*P<0.05$, $**P<0.01$, $***P<0.001$*), n=5 independent batch differentiations per clone, batch-corrected with ComBat. C, D, O, P: Two-way ANOVA, n= 3 batch differentiations. Dashed line in violin plots represents mean ±SEM. Scale bars 20 μm.*

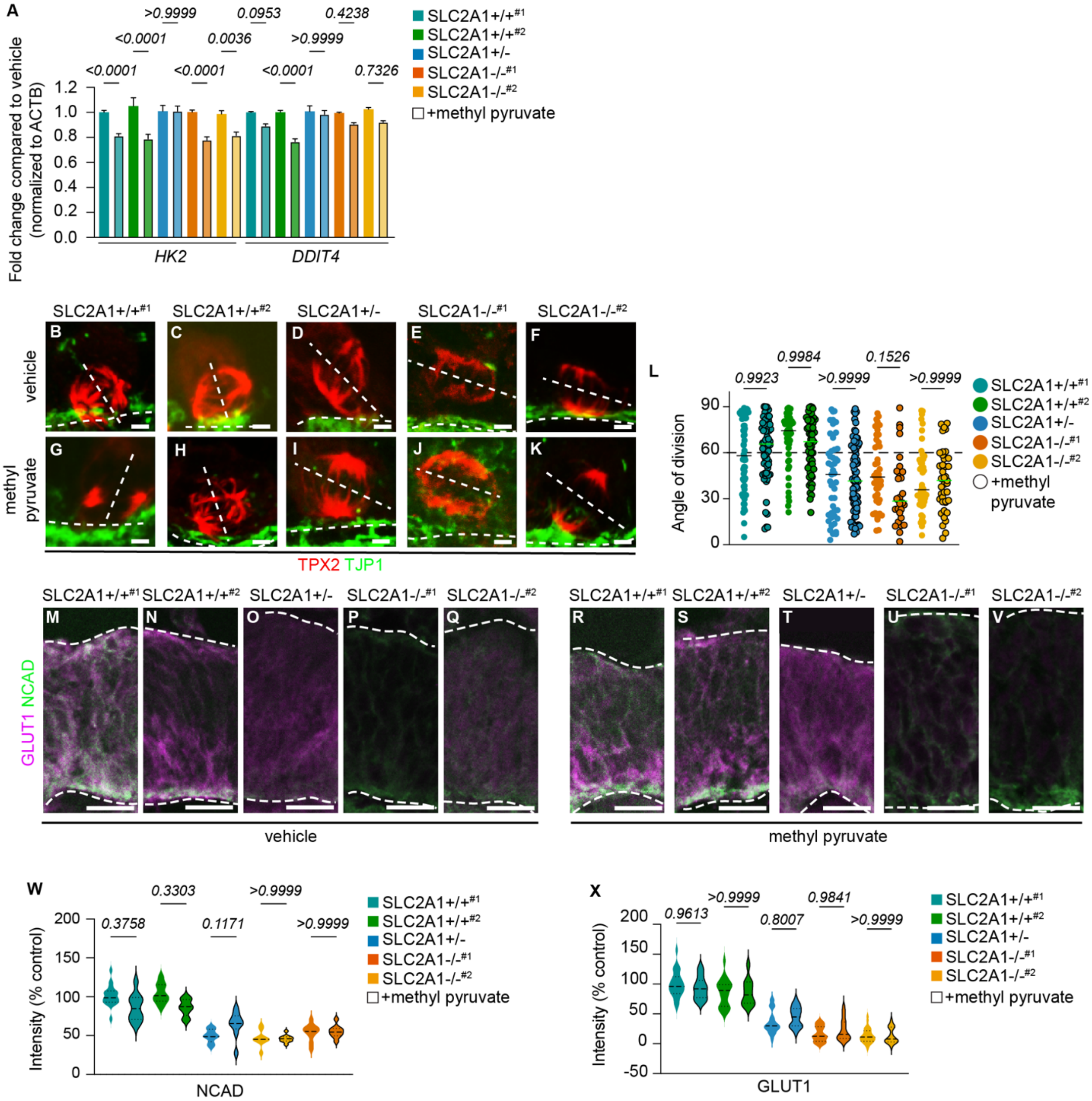


**Fig. S5. Related to Figure 3.**

(**A**) Quantification of RT-qPCR analysis of *HK2* and *DDIT4* fold change in control, SLC2A1+/- and SLC2A1-/- COs treated with methyl pyruvate compared to vehicle-treated within genotype. The red line demarcates no change. (**B-K**) Angle of TPX2+ aRG divisions relative to TJP1+ luminal surface in control, SLC2A1+/- and SLC2A1-/- day 14 COs treated with vehicle and methyl pyruvate. (**L**) Quantification of division angle in control, SLC2A1+/- and SLC2A1-/- aRG treated with vehicle or WZB117. (**M-V**) Immunohistochemical analysis of GLUT1 and NCAD in control,

SLC2A1+/- and SLC2A1-/- COs at day 14 after treatment with vehicle or methyl pyruvate. (**W-X**) Quantification of NCAD and GLUT1 intensity at the apical surface of control, SLC2A1+/- and SLC2A1-/- COs at day 14 after treatment with vehicle or methyl pyruvate. *A, L, W, X: Two-way ANOVA, n= 3 batch differentiations. Dashed line in violin plots represents mean ±SEM.*

*Scale bars: 1 μm (B-K), 20 μM (M-V).*

Supplemental Figure 6

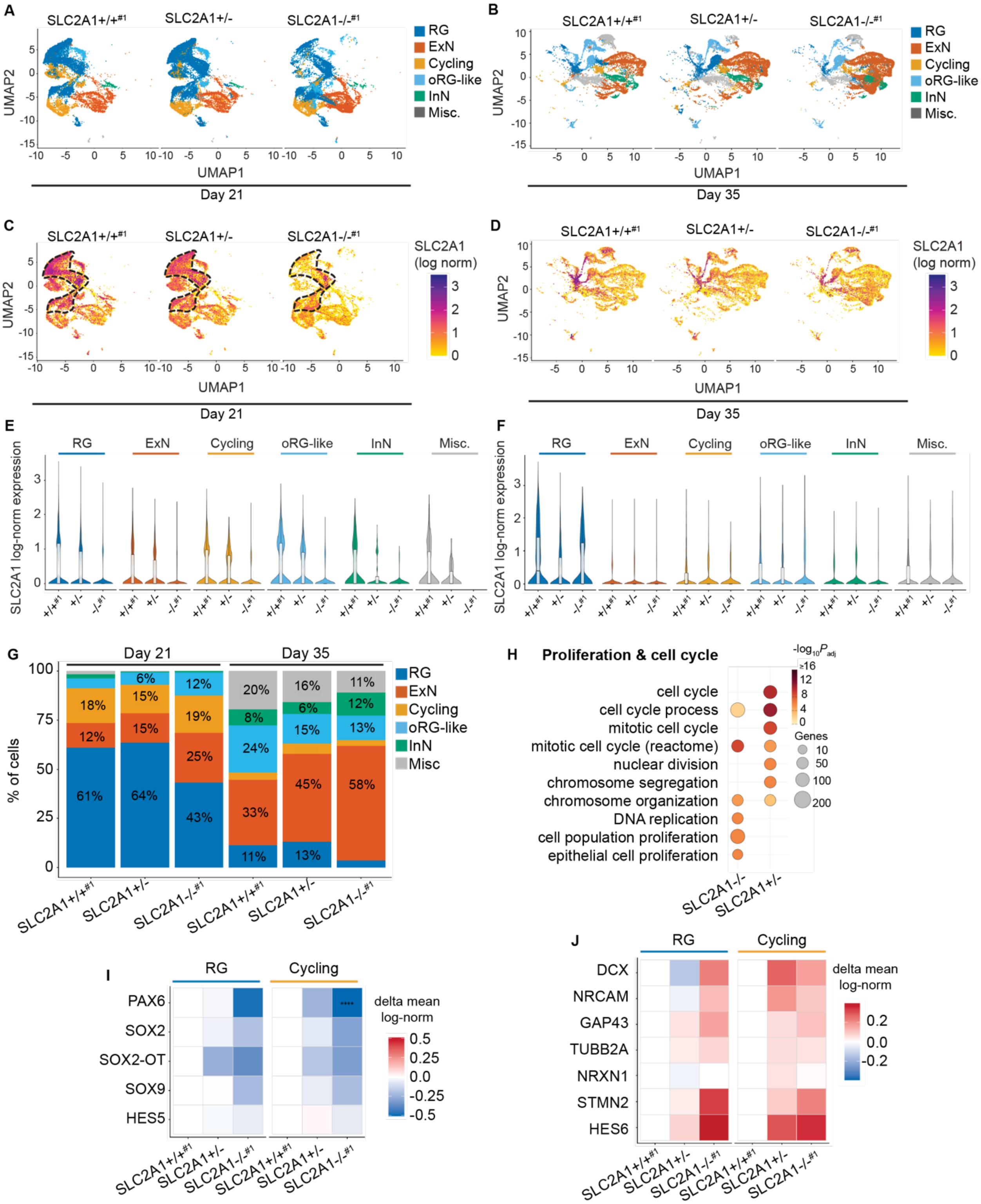


**Fig. S6. Related to Figure 3.**

(**A-B**) UMAP analysis of cell clusters identified in control, SLC2A1+/- and SLC2A1-/- cerebral organoids at day 21 and 35. (**C-D**) Comparative SLC2A1 expression in cell clusters identified in control, SLC2A1+/- and SLC2A1-/- cerebral organoids at day 21 and 35. (**E-F**) Violin plots representing SLC2A1 expression levels in cell clusters identified in control, SLC2A1+/- and SLC2A1-/- cerebral organoids at day 21 and 35. (**G**) Proportion of cell clusters in total cells in control, SLC2A1+/- and SLC2A1-/- cerebral organoids at day 21 and 35. (H) Dot plot of GO terms related to progenitor identity and neuronal differentiation in SLC2A1+/- and SLC2A1-/- COs at day 21. (**H**) Dot plot of misregulated GO terms associated with cell cycle, proliferation, and cell division in SLC2A1+/- and SLC2A1-/- RG at day 21. (**I-J**) Heatmaps of delta mean log-norm of significantly misregulated differentially expressed genes involved in progenitor identity and neurogenesis in control, SLC2A1+/- and SLC2A1-/- RG and cycling cells at day 21. DEG and GO term analyses are included in Tables S1-8.

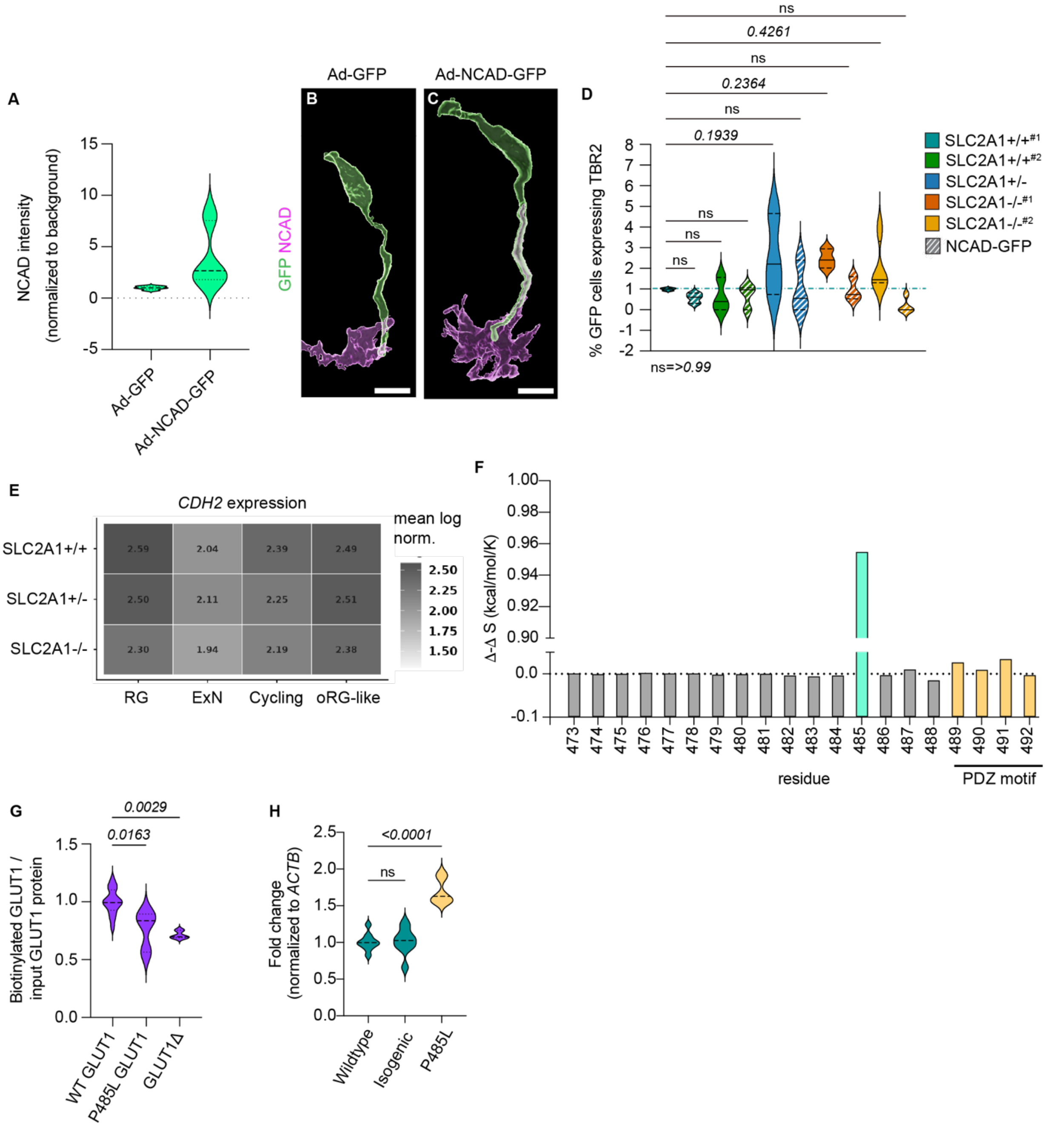


**Fig. S7. Related to Figures 4 and 5.**

(**A**) Quantification of N-Cadherin fluorescence intensity in GFP+ cells in COs infected with Ad-GFP and Ad-NCAD-GFP viruses. (**B-C**) 3D surface rendering of GFP and NCAD expression in GFP-labeled aRG. (**D**) Quantification of the percentage of GFP+ cells expressing NGN2 in control, SLC2A1+/- and SLC2A1-/- COs infected with Ad-GFP or Ad-hNCadherin-GFP. (**E**) Heatmap representation of *CDH2* expression (mean log-normalized) in control$^{\#1}$, SLC2A1+/- and SLC2A1-/-$^{\#1}$ RG, Excitatory neuron (ExN), cycling cell, and oRG-like populations at day 21. (**F**) Predicted change in vibrational entropy (ΔΔS_Vib, kcal/mol/K) for each residue of GLUT1 upon introduction of the P485L substitution, calculated with DynaMut using the ENCom method and the AlphaFold model of human GLUT1 as the wildtype structure. Positive values indicate increased flexibility. Residues 470-492 are shown; all residues outside this window were 0. The mutated residue is turquoise; PDZ motif residues are yellow. **(G)** Quantification of membrane-associated wild-type GLUT1, GLUT1Δ, and GLUT1$^{P485L}$ compared to input GLUT1 protein. (**H**) Quantitative RT-PCR analysis of *SLC2A1* expression in wildtype, isogenic control, and P485L iPSCs. *D: Two-way ANOVA, n=4 independent batch differentiations. G, H: Student’s t-test. n=3 independent differentiation batches. Scale bars: 10 μM. Black dashed lines in violin plots represent mean ±SEM. Dashed teal line in D represents the mean of SCL2A1+/+*$^{\#1}$ *-Ad-GFP. ns=p>0.99.*

| source | term_id | term_name | p_value | term_size | intersection_size | direction |
|---|---|---|---|---|---|---|
| **GO:BP** | GO:0022402 | cell cycle process | 1.23112678771043E-11 | 89 | 89 | Up |
| **GO:BP** | GO:0007049 | cell cycle | 6.2108413739914E-11 | 94 | 93 | Up |
| **GO:BP** | GO:0000278 | mitotic cell cycle | 6.61035779446747E-09 | 76 | 76 | Up |
| **GO:BP** | GO:1903047 | mitotic cell cycle process | 4.1813108746646E-08 | 72 | 72 | Up |
| **GO:CC** | GO:0005654 | nucleoplasm | 9.04943583031182E-07 | 93 | 89 | Up |
| **REAC** | REAC:R-HSA-1640170 | Cell Cycle | 9.61475960837599E-07 | 65 | 65 | Up |
| **GO:BP** | GO:0010564 | regulation of cell cycle process | 1.49089626838742E-06 | 64 | 64 | Up |
| **GO:BP** | GO:0051726 | regulation of cell cycle | 4.22832815359188E-06 | 70 | 69 | Up |
| **GO:BP** | GO:0000280 | nuclear division | 8.43087244079095E-06 | 60 | 60 | Up |
| **GO:BP** | GO:0048285 | organelle fission | 8.43087244079095E-06 | 60 | 60 | Up |
| **GO:BP** | GO:0007399 | nervous system development | 1.89723580308931E-05 | 2597 | 23 | Down |
| **GO:CC** | GO:0043228 | membraneless organelle | 1.90522245740126E-05 | 138 | 123 | Up |
| **GO:CC** | GO:0043232 | intracellular membraneless organelle | 1.90522245740126E-05 | 138 | 123 | Up |
| **REAC** | REAC:R-HSA-69278 | Cell Cycle, Mitotic | 1.97904102072285E-05 | 58 | 58 | Up |
| **GO:CC** | GO:0032991 | protein-containing complex | 2.77468572078974E-05 | 120 | 109 | Up |

**Table S1. Top 15 Gene Ontology terms misregulated in SLC2A1+/- radial glia at day 21. (Related to Figure 3).**

| source | term_id | term_name | p_value | term_size | intersection_size | direction |
| --- | --- | --- | --- | --- | --- | --- |
| **GO:BP** | GO:0048731 | system development | 1.41567034799055E-27 | 4023 | 273 | Down |
| **GO:BP** | GO:0048856 | anatomical structure development | 8.9939900174926E-25 | 5948 | 346 | Down |
| **GO:BP** | GO:0032502 | developmental process | 3.50208226436504E-24 | 6535 | 367 | Down |
| **GO:BP** | GO:0048513 | animal organ development | 1.32267887460651E-23 | 3018 | 216 | Down |
| **GO:BP** | GO:0007275 | multicellular organism development | 3.54846091835775E-23 | 4690 | 289 | Down |
| **GO:BP** | GO:0009653 | anatomical structure morphogenesis | 1.55380359671945E-20 | 2699 | 193 | Down |
| **GO:BP** | GO:0030154 | cell differentiation | 3.42892949808558E-17 | 4443 | 261 | Down |
| **GO:BP** | GO:0048869 | cellular developmental process | 3.42892949808558E-17 | 4444 | 261 | Down |
| **GO:BP** | GO:0032501 | multicellular organismal process | 3.49883112327732E-17 | 7337 | 375 | Down |
| **GO:BP** | GO:0007399 | nervous system development | 2.12502176722065E-16 | 2597 | 177 | Down |
| **GO:BP** | GO:0050789 | regulation of biological process | 2.74802851896174E-15 | 12397 | 543 | Down |
| **GO:BP** | GO:0048522 | positive regulation of cellular process | 9.90097529594229E-15 | 5739 | 305 | Down |
| **GO:BP** | GO:0065007 | biological regulation | 1.7529001676222E-14 | 12804 | 553 | Down |
| **GO:BP** | GO:0050794 | regulation of cellular process | 1.7529001676222E-14 | 11962 | 526 | Down |
| **GO:BP** | GO:0023051 | regulation of signaling | 2.38368889547018E-14 | 3473 | 210 | Down |

**Table S2. Top 15 Gene Ontology terms misregulated in SLC2A1-/- radial glia at day 21. (Related to Figure 3).**

| gene | avg_log2FC | pct.1 | pct.2 | p_val | p_val_adj |
| --- | --- | --- | --- | --- | --- |
| **PUS7L** | -9.78577438437432 | 0.119 | 0 | 0 | 0 |
| **MIR3171HG** | -2.37340401982635 | 0.161 | 0.039 | 2.50418252687544E-218 | 1.57147470291541E-213 |
| **ADAMTSL1** | -1.8975128078592 | 0.582 | 0.315 | 0 | 0 |
| **PKIB** | -1.70092066233819 | 0.11 | 0.048 | 2.40529541414453E-73 | 1.50941908419226E-68 |
| **IL1RAPL2** | -1.34170686213024 | 0.332 | 0.187 | 1.5873041642027E-163 | 9.96096855203763E-159 |
| **CAPS2** | -1.21536438888336 | 0.307 | 0.186 | 1.85818546565888E-135 | 1.16608570711957E-130 |
| **COBL** | -1.17355014616401 | 0.144 | 0.094 | 1.01045445668984E-38 | 6.34100589751143E-34 |
| **INPP4B** | -1.17183207173345 | 0.444 | 0.326 | 5.77495554677798E-134 | 3.62401560382505E-129 |
| **MIR9-3HG** | -1.15881457806609 | 0.121 | 0.075 | 8.80977069069531E-36 | 5.52848349923893E-31 |
| **MRPL45P2** | -1.13480650762209 | 0.117 | 0.077 | 4.17401548001395E-29 | 2.61936167432795E-24 |
| **DIAPH3** | 1.15020363098248 | 0.126 | 0.222 | 5.38092935755469E-85 | 3.37674840903987E-80 |
| **KIF2C** | 1.16248873916462 | 0.056 | 0.114 | 9.99806753602455E-56 | 6.27418730155685E-51 |
| **CDCA2** | 1.17749231619374 | 0.059 | 0.119 | 3.57547635949501E-58 | 2.2437544346375E-53 |
| **ENSG00000268119** | 1.1798857899465 | 0.079 | 0.201 | 2.26701431388797E-145 | 1.42264216253726E-140 |
| **SPC25** | 1.24665167929158 | 0.055 | 0.126 | 3.6799309381109E-77 | 2.30930386090212E-72 |
| **CDC25C** | 1.31934405031559 | 0.052 | 0.108 | 3.48458549066892E-56 | 2.18671677881438E-51 |
| **HSPA1A** | 1.50491817654547 | 0.04 | 0.122 | 3.06914952259693E-111 | 1.92601409141048E-106 |
| **ZNF280D** | 2.03506294003034 | 0.027 | 0.137 | 5.19541434965709E-193 | 3.26033032098381E-188 |
| **CEBPZOS** | 5.06869942429302 | 0.003 | 0.117 | 9.45125212779526E-280 | 5.93103876027664E-275 |
| **TYW3** | 10.0297541369524 | 0 | 0.127 | 0 | 0 |

**Table S3. Top 10 down-regulated and up-regulated differentially expressed genes in SLC2A1+/- radial glia at day 21.**

| gene | avg_log2FC | pct.1 | pct.2 | p_val | p_val_adj |
| --- | --- | --- | --- | --- | --- |
| **LINC01515** | -4.36861476212048 | 0.328 | 0.021 | 0 | 0 |
| **ADAMTSL1** | -4.17803635901948 | 0.582 | 0.108 | 0 | 0 |
| **IL1RAPL2** | -3.10883776319207 | 0.332 | 0.07 | 0 | 0 |
| **NR2E1** | -2.75044499186689 | 0.102 | 0.018 | 1.6067430590388E-110 | 1.00829553926921E-105 |
| **PCDH15** | -2.5544662081266 | 0.364 | 0.12 | 0 | 0 |
| **LRRC3B** | -2.45508328940901 | 0.225 | 0.055 | 9.80414229504104E-227 | 6.15249145583006E-222 |
| **FILIP1** | -2.43550363837483 | 0.161 | 0.041 | 8.70978771252121E-150 | 5.46574018111556E-145 |
| **EMX2OS** | -2.41368546551496 | 0.451 | 0.143 | 0 | 0 |
| **FAP** | -2.4070322098292 | 0.12 | 0.03 | 6.25845651737216E-107 | 3.92743180291172E-102 |
| **INPP4B** | -2.4042413444501 | 0.444 | 0.224 | 1.3477844276158E-291 | 8.45788639706017E-287 |

| | | | | | |
| --- | --- | --- | --- | --- | --- |
| **EYA2** | 2.75223420078689 | 0.1 | 0.197 | 5.2689947236104E-91 | 3.30650494885447E-86 |
| **LINC01748** | 2.99036241148389 | 0.015 | 0.104 | 2.91036474477255E-163 | 1.82637029193457E-158 |
| **KIRREL3** | 3.00617904578759 | 0.095 | 0.389 | 0 | 0 |
| **EBF2** | 3.07603610902025 | 0.03 | 0.114 | 1.92043340737863E-118 | 1.20514878046638E-113 |
| **OLIG3** | 3.11133127276993 | 0.036 | 0.254 | 0 | 0 |
| **MYBPC1** | 3.1433953970612 | 0.041 | 0.251 | 0 | 0 |
| **ENSG00000231252** | 3.74325227512636 | 0.013 | 0.128 | 1.22578725616773E-233 | 7.692305347355E-229 |
| **TFAP2B** | 4.00577795847283 | 0.021 | 0.155 | 1.84664435056527E-258 | 1.15884319575373E-253 |
| **ONECUT1** | 4.13151517594424 | 0.016 | 0.141 | 2.9435365144802E-253 | 1.8471869042969E-248 |
| **CLDN5** | 4.32004051000114 | 0.007 | 0.108 | 3.34940239471842E-218 | 2.1018839787816E-213 |

**Table S4. Top 10 down-regulated and up-regulated differentially expressed genes in SLC2A1-/- radial glia at day 21.**

**Data S1. (separate file)**
Related to Figure 1 and Supplemental Figure 1.

**Data S2. (separate file)**

Related to Figure 2 and Supplemental Figures 2 and 3.

**Data S3. (separate file)**

Related to Figure 3 and Supplemental Figures 4- 6.

**Data S4. (separate file)**

Related to Figure 4 and Supplemental Figure 7.

**Data S5. (separate file)**

Related to Figure 5 and Supplemental Figure 7.
